# Multilayer plastic responses to ungulate experimental herbivory: phenotypic, hormonal, transcriptomic and epigenetic changes in *Erodium cicutarium*

**DOI:** 10.64898/2026.11.25.766170

**Authors:** Javier Puy, Mónica Medrano, Rubén Martín-Blázquez, Conchita Alonso

## Abstract

- Herbivory is a major selective force, and DNA methylation may mediate rapid phenotypic adjustments to it. However, evidence that herbivory-induced plasticity is adaptive and epigenetically regulated is scarce, especially for ungulates.
- We combined a field study *of Erodium cicutarium* inside and outside ungulate exclosures with a greenhouse experiment on full-sib plants, half demethylated with 5-azacytidine, subjected to simulated mechanical herbivory, herbivory plus ungulate saliva, or no damage. We measured global DNA methylation, functional, performance and reproductive traits, as well as phytohormones and the transcriptome.
- Damaged plants grew slower, flowered later and had lower fitness, yet still produced many seeds; they shifted towards a root-allocating phenotype with more acquisitive leaf and root traits, which selection analyses suggested were adaptive. Most phytohormones declined after damage, whereas saliva raised jasmonates and elicited a distinct transcriptional response. Herbivory reduced global DNA methylation in the field and greenhouse, while experimental demethylation weakened phenotypic integration and divergence among herbivory treatments.
- Herbivory triggers multilayered extensive phenotypic adjustments that increase tolerance and sensitivity to herbivory that may partly compensate the detrimental effect of biomass loss, and DNA methylation appears to mediate it. Ungulate saliva acts as a chemical cue refining this response, linking herbivore-driven epigenetic change to tolerance and rapid adaptation in grazed populations.

## Introduction

Herbivory, the consumption on living plant parts by animals, is a major driving ecological force that has shaped the evolution and adaptation of plants and modulates community structure and species coexistence (Agrawal *et al*., 2007; Valladares *et al*., 2015). This impact is known to be especially pronounced in the Mediterranean Basin, notably in protected and mountainous regions, where populations of wild ungulates, have grown beyond sustainable levels (Noy-Meir *et al*., 1989; Pugnaire *et al*., 2024; Domínguez Lozano *et al*., 2025). To cope with herbivore browsing, plant populations are known to strengthen their defence mechanisms through resistance (the ability to reduce or avoid damage) and tolerance (the ability to reduce the fitness cost due to damage) to herbivory (Núñez-Farfán *et al*., 2007; Carmona *et al*., 2011). These strategies can arise through rapid adaptive microevolution or phenotypic plasticity, enabling plants to adjust their morphology, physiology, and biochemistry to mitigate the negative effects of herbivores (Karban, 2011). Numerous examples illustrate phenotypic plasticity showing how plants increase their resistance in response to herbivory, for instance by altering their architecture to reduce herbivore accessibility (Mopper *et al*., 1991), increasing spinescence (Obeso, 1997; Herrera & Bazaga, 2013), toughness of the leaves or reducing palatability (Gorné & Díaz, 2022), or adjusting the concentration of chemical defences (Ohse *et al*., 2017; Agrawal *et al*., 2018; Malacrinò *et al*., 2024). However plants can also enhance their tolerance, as shown for example by Gorné & Díaz (2022) where grass species modified their leave traits towards more acquisitive syndromes (e.g. higher SLA) to enable fast recovery of foliar investment by developing ‘cheaper’ leaves with greater photosynthetic capacity. Yet tolerance responses are not restricted to aboveground organs: root traits, which govern water and nutrient uptake and storage and often shift together with leaf traits along the plant economics spectrum, remain comparatively understudied in the context of herbivory despite their likely contribution to regrowth (Coughenour, 1985; McInenly *et al*., 2010; Moreira *et al*., 2012). Because damage triggers coordinated changes across multiple organisational levels, from gene expression to whole-plant morphology, integrating diverse trait types—including root, phenological, hormonal and transcriptomic traits alongside the more commonly studied leaf traits—is needed to capture the full extent of the tolerance response (Stowe *et al*., 2000; Arnold, 2005; Blows, 2007).

Epigenetic changes, such as DNA methylation, have been proposed as the most proximate regulators of plant phenotypic plasticity (Herman *et al*., 2014; Puy *et al*., 2021a). Through changes in DNA methylation plants are able to rapidly adjust their phenotype in response to biotic interactions (Alonso *et al*., 2019; Puy *et al*., 2021a; Troyee *et al*., 2022), while retaining the ability to reverse these modifications if environmental conditions change. Moreover, a key aspect of both herbivory induction and epigenetic modifications, is the ability to be transmitted through newly developing tissues and across generations (Bonduriansky *et al*., 2012; Alonso *et al*., 2019; Sobral *et al*., 2021; Cooper & Ton, 2022). This means the inheritance of the stress memory, for which plants maintain a defensive alertness state that is passed on to offspring, which could enhancing their efficiency of herbivory response in successive generations, offering an adaptive advantage in environments where herbivory is recurrent (Aguirrebengoa *et al*., 2018; Sobral *et al*., 2021). However, establishing a direct link between epigenetic variation and herbivory induced plasticity and adaptation is complex, particularly in wild natural populations, because the highly dynamic nature of the epigenetic variation and because it is genetically dependent (i.e., genetic rather than epigenetic adaptation) (Sammarco *et al*., 2024; Baduel *et al*., 2024). A crucial step towards this goal would be to experimentally demonstrate a relationship between methylation differences induced by herbivory and phenotypic changes while controlling for genetic variation. Experimental demethylation—which by applying demethylating agents such as 5-azacytidine (5-azaC) to the plants causes partial demethylation of the genome and, thus, also on those changes induced by the herbivory—allows to indirectly uncover whether the phenotypic variation was mediated by DNA methylation (Puy *et al*., 2018; Alonso *et al*., 2019).

A growing body of research shows that plants not only respond to biomass removal but recognize specific signals from their herbivores to fine-tune their defensive responses accordingly (reviewed in Erb et al., 2012). For example, salivary cues have been shown to amplify the levels of phytohormones beyond what would be expected from mere mechanical damage (Schäfer *et al*., 2011) and to activate specific plant hormone regulatory pathways (Erb *et al*., 2012). Although relatively fewer studies, and limited to tree and grass species, have focused specifically on plant responses to ungulate saliva, existing research, has demonstrated that it can stimulate aboveground compensatory growth and branching (Bergman, 2002; Zhang et al., 2007), carbohydrate mobilization (Liu *et al*., 2012), and the production of phytohormones such as salicylic acid and cytokinins (Ohse *et al*., 2017). We investigated the phenotypic and epigenetic responses triggered by ungulate herbivory in *Erodium cicutarium*, an annual ruderal plant which is considered a preferred forage species for ruminants (Smith, 1953; Howard, 1992; Francis *et al*., 2012) and is known for its tolerance under intense grazing pressure in its introduced range (Howard, 1992; Kimball & Schiffman, 2003). Owing to its rapid life cycle and high seed output, *E. cicutarium* also serves as an ideal model species for studying herbivory driving potential microevolutionary changes in natural populations—a gap where empirical evidence remains limited (Agrawal et al., 2012; Turley et al., 2013).

Here we tested whether ungulate herbivory triggered epigenetic adjustments, and how these modifications control the individual phenotypic response and adaptation to the herbivory. Furthermore, to distinguish the specific effects of saliva and to explore the potential involvement of epigenetic mechanisms in the perception of ungulate salivary elicitors, we examined changes in phenotype and DNA methylation following physical damage with and without saliva application. Specifically, we tested whether (1) herbivory triggered changes in DNA methylation both, in natural populations of *E. cicutarium* in SE Spain and under greenhouse-controlled conditions on an inbred line, i.e. genetically similar individuals. Additionally, we included an experimental demethylation treatment in the greenhouse experiment to test whether the responses to herbivory was epigenetically mediated. Thus, we analysed whether (2) simulated herbivory mediated any phenotypic modifications and whether (3) altering the epigenetic status of the plant modified the response. We hypothesised that demethylated individuals will response less to herbivory, having less plasticity or with less adaptive influence. Finally, (4) we explored whether the application of saliva triggered any specific response compared to mechanical damage alone.

## Material and Methods

### Study species

*Erodium cicutarium* (L.) L’Hér. (Geraniaceae), an annual ruderal herb native to the Mediterranean basin, although found globally in diverse habitats throughout temperate areas with hot summers, is a self-compatible fast-growing species with autonomous pollination. It is an important grazing plant for cattle in pastures of Europe and non-native areas and is among preferred plant species in the diet of wild and domestic ruminants (Smith, 1953; Howard, 1992; Francis et al., 2012).

### Experimental set-up

#### Field study

The study was conducted in the Sierras de Cazorla, Segura y Las Villas Natural Park (Jaén province, southeastern Spain), an area with a high density of ungulates, resulting in intense grazing pressure that can severely impact many plant species (Domínguez Lozano *et al*., 2025). As a conservation strategy, ungulate herbivory-exclusion zones have been established across the park for approximately 40 years (Velamazán *et al*., 2025). Taking profit of these installations, we aim to test whether distinctive genomic DNA methylation levels appeared among individuals with contrasted herbivory regimes. For this purpose, fully developed leaves without signs of damage or senescence were collected from approximately 20 individuals of *E. cicutarium* both inside and outside the exclusion zone in three locations: Puerto Llano (PLL; 15 and 18 individuals inside and outside respectively), Nava Correhuelas (NCH; 20 in each), and Puerto Lézar (PLE; 20 in each). Note that despite separated by a fence, each location could be considered a single metapopulation.

#### Greenhouse experiment

The aim of this experiment was to test how herbivory affects plant phenotype and performance and whether these changes were mediated via DNA methylation. For this purpose, we conducted a four-month greenhouse experiment (Nov 22 – March 23) where full-sib individuals of *E. cicutarium*, were grown with or without simulated herbivory; and for half of them, their epigenetic status was altered via DNA demethylation. Experimental demethylation is a well-established method that, by removing epigenetic marks with 5-azaC, allows us to test whether herbivory-induced phenotypic response have been mediated by epigenetic mechanisms (Alonso *et al*., 2017, 2019; Puy *et al*., 2018, 2021b,a).

The seeds used in this study were full-siblings of one inbred line, meaning that have been produced in the greenhouse by repeated selfing over several generations to ensure homogeneous genetic and environmental variation for the starting plant material. The source population was located within the same study region of the field study (i.e. Cazorla mountains, Puerto del Tejo population) outside any herbivory-exclusion zone. All the seeds were slightly scarified with sandpaper, soaked in 200 µL of either Control or a 500µM 5-azacytidine dissolution for two days (Puy *et al*., 2018), and then germinated in seedling nursery trays. After 15 days of germination, 90 seedlings, i.e. 45 individuals per demethylation treatment: control and demethylated, were transplanted individually into pots (10.5 cm diameter by 8 cm deep). The substrate of the pots consisted of a 1:1 mixture of sand and commercial soil (Gramoflor) to provide a good soil structure for the plant.

The demethylation treatments were factorially combined with three levels of herbivory, thus comprising fifteen replicates per herbivory level (Fig. S1). First, an artificial mechanical herbivory (hereafter named “MH”) in which all the aboveground vegetative part was cut avoiding damage to the rosette bud (c. 1 cm above the surface level). Second, an identical mechanical herbivory followed by the application of Iberian ibex (*Capra pyrenaica*) saliva (“HS”) on the damaged surface as a chemical cue of herbivory (Ohse et al. 2016). And third, the undamaged controls (“UN”). Herbivory was applied at two events: a first induction to 35-day-old plants, and a second one after two weeks. For the ibex saliva application, we used saliva provided by the “Nava de San Pedro” Ibex Reference Center, which was sampled from twelve individuals, frozen for storage and pooled together to homogenize and obtain sufficient material. After the clipping was done, we brushstroke the saliva ensuring an even layer on the leaf surface.

One month after the second induction, i.e. when all plants were visually recovered from the removal of the aboveground part, two leaves from each individual were taken. One was used to measure several leaf traits and global DNA methylation, and the other one was flash frozen in liquid nitrogen and stored at -80 ᵒC to quantify phytohormones on half of the replicates, and transcriptomic analysis on the other half (see below *Measured variables* for details). Plants were watered regularly and maintained for one month after the start of flowering, when all were harvested and the rest of traits measured (see below *Measured variables*).

### Measured variables

#### Global DNA methylation

To quantify the global DNA methylation for the field study and the greenhouse experiment, the dried leaves of the selected individuals were first homogenized to a fine powder using a Retsch MM 200 mill. Total genomic DNA was extracted using Bioline ISOLATE II Plant DNA Kit and quantified using a Qubit fluorometer 2.0 (Thermo Fisher Scientific, Waltham, MA, USA). A 100 ng aliquot of DNA extract was digested with 3 U of DNA Degradase PlusTM (Zymo Research, Irvine, CA, USA), a nuclease mix that degrades DNA to its individual nucleoside components. Digestion was carried out in a 40 µl volume at 37 °C for 3 h, and terminated by heat inactivation at 70 °C for 20 min. Two independent replicates of digested DNA per individual for the field study, and three per individual for the greenhouse experiment were processed to estimate global cytosine methylation more precisely. Selective derivatization of cytosine moieties with 2-bromoacetophenone under anhydrous conditions and subsequent reverse phase HPLC with spectrofluorimetric detection, were conducted in randomized order for all samples. The percentage of total cytosine methylation on each replicate was estimated as 100*5mdC/(5mdC + dC), where 5mdC and dC are the integrated areas under the peaks for 5-methyl-2’-deoxycytidine and 2’-deoxycytidine, respectively (Alonso *et al*., 2016).

#### Performance and functional traits

Weekly, starting 15 days after transplantation along the following two months (86 days after transplantation), we counted the total number of leaves and measured the length of the longest leaf and the maximum diameter of the rosette (centimetres) to estimate individual growth rates for all plants. Using quassipoisson regressions, we regressed the eight measurements per plant against time (in days) for the three study variables and we used the slopes of these regressions as indicators of the growth rates (i.e. rosette growth, leaf growth and leaf production rate), with greater slopes indicating faster growth.

For each individual (N = 90) we measured several above- and belowground vegetative traits connected with the so-called ‘plant economic spectrum’ (Reich, 2014; Díaz *et al*., 2016), reflecting resource use and acquisition strategies in plants. One month after the second induction, one leaf per plant was used to estimated specific leaf area (SLA; leaf area per dry mass, mm^2^/mg) and leaf dry matter content (LDMC; leaf dry mass per leaf fresh mass, mg/mg) by weighing it for fresh mass, scanning it to estimate leaf area, and then drying it with silica gel at ambient temperature to obtain dry mass. Those exact leaf was then used to quantify the global DNA methylation of each individual (see above *Global DNA methylation*).

Flowering date of each individual was recorded, and until individuals flowered up to ten inflorescences, we recorded flowers per inflorescence, proportion of flowers that set fruit (fruits per flower), and seeds per fruit to quantify three measures of individual reproductive fitness. Finally, at the end of the experiment, vegetative height was recorded and above and belowground parts were harvested and washed, oven-dried for 48 h at 60 °C and weighed to quantify total biomass and root biomass allocation (i.e. root mass fraction, RMF; root biomass per total biomass, g/g). A subsample of fine roots (ca. 6 cm^2^, avoiding the tap root) of each root system was scanned at 600 dpi to determine the root length, and average root thickness (diameter, mm) using the image analysis software RhizoVisionExplorer 2.0.3 v2. 0.3 (Seethepalli & York, 2020). The subsample was then dried in silica gel and weighed to estimate specific root length (SRL; root length per dry mass, m/g). All traits were measured following the protocols described in Pérez-Harguindeguy et al. (2013).

For clarity, throughout the manuscript we refer to performance traits as the reproductive traits recorded during flowering and fruiting (flowers per inflorescence, fruit set, seed set), and to functional traits as those related to the plant resource-use strategy (SLA, LDMC, RMF, SRL, root diameter) and size-related measures recorded at harvest (height, total biomass). Phenology is flower phenology (day of flowering) and growth-rate estimates derived from regression of repeated non-destructive measurements (lateral rosette growth, leaf growth and leaf production rate). functional traits as those related to the plant resource-use strategy (SLA, LDMC, RMF, SRL, root diameter). Although size or phenology might be considered performance traits since they characterise individual vigour they are analysed together with functional traits given its close association with the resource-use strategy and biomass allocation.

#### Phytohormone quantification

For practical reasons, only six individuals per herbivory and demethylation treatment combination were analysed using the second leaf collected one month after the second induction and flash-frozen in liquid nitrogen. Samples were sent to the Plant Hormone Quantification Service at IBMCP (Valencia, Spain) to quantify the four most important phytohormones in stress-response in plants: auxins (IAA), jasmonates (JA), salicidic acid (SA), and abscisic acid (ABA). After the lyophilization of the frozen leaf blade material collected (about 150 mg fresh weight), two samples from each individual were separated and independently analysed. Then, each sample was suspended in 80% methanol 1% acetic acid containing internal standards and mixed by shaking during one hour at 4°C. The extract was kept a -20°C overnight and then centrifuged and the supernatant dried in a vacuum evaporator. The dry residue was dissolved in 1% acetic acid and passed through an Oasis HLB (reverse phase) column as described in Seo et al. (2011). The dried eluate was then dissolved in 5% acetonitrile-1% acetic acid, and the hormones were separated using an autosampler and reverse phase UHPLC chromatography (2.6 µm Accucore RP-MS column, 100 mm length x 2.1 mm i.d.; ThermoFisher Scientific) with a 5 to 50% acetonitrile gradient containing 0.05% acetic acid, at 400 µL/min over 21 min. The hormones were analyzed with a Q-Exactive mass spectrometer (Orbitrap detector; ThermoFisher Scientific) by targeted Selected Ion Monitoring (SIM). The concentrations of hormones in the extracts were determined using embedded calibration curves and the Xcalibur 4.0 and TraceFinder 4.1 SP1 programs. The internal standards for quantification of each of the different plant hormones were the deuterium-labelled hormones, except for JA, for which the compound dhJA was used.

#### Transcriptomic analysis

Another six flash-frozen leaves per treatment were sent for RNA sequence to Macrogen Inc. (Seoul, Republic of South Korea) where both RNA extraction and sequencing were performed. RNA-seq libraries were generated using Truseq Stranded mRNA Library Prep kit (20020595, Illumina). Illumina sequencing was performed using a NovaSeq6000 machine, generating paired-end reads of 151 bp length. Illumina reads are available in the Sequence Read Archive (SRA) from NCBI, under BioProject reference PRJNA1129331. Reads were trimmed out of low quality positions and Illumina adapters with Trimmomatic v0.39 (Bolger et al., 2014), using the options ‘-phred33 ILLUMINACLIP:$adapter_fasta_file:2:30:10 LEADING:28 TRAILING:28 SLIDINGWINDOW:4:15 MINLEN:30’. Trimmed reads were aligned to the draft genome of *E. cicutarium* v2 (NCBI Genome accession number JBDFRG000000000) with STAR v2.7.10 (Dobin *et al*., 2013), with options ‘--sjdbOverhang 149 --quantMode TranscriptomeSAM GeneCounts --twopassMode Basic --outSAMunmapped Within --outSAMtype BAM SortedByCoordinate’. Counts of fragments (paired reads) mapped to gene models were extracted with *featureCounts* v2.0.3 command from the Subread package (Liao *et al*., 2014), with options ‘-p -s 0 -g parent -t exon’. The fragment counts per gene were normalized using the DESeq2 median of ratios method (Love *et al*., 2014). Genes with less than 100 fragment counts across all samples were discarded from subsequent analyses.

A total of 1,440 million pair-end reads of 151 bps length were produced (27.4 - 42.2 million reads per sample, mean ± SE = 40.00 ± 0.78) by the Illumina RNA sequencing. After trimming, 1,427 million pair-end reads remained (27.2 - 41.8 million reads per sample, mean ± SE = 39.64 ± 0.77), with lengths ranging from 32 to 151 bps. Mean ± SE read mapping rate to *E. cicutarium* draft genome was 85.18 ± 0.24 % (range per sample: 81.90 % - 88.00 %). After raw fragment count summarizing and filtering by expression values, a total of 62,517 gene models with more than 100 mapped fragments across all samples were considered for differential gene expression analysis.

### Statistical analysis

All analyses were carried out using R Statistical Software (v.4.2.2; R Core team, 2021) with α = 0.05 as the significance threshold.

#### Global DNA methylation

To test the effect of herbivory on global DNA methylation, linear mixed models were used including plant as a random factor since two or three replicate measurements per plant were taken. While in the field study, the herbivory exclusion (two levels), the effect of provenance (PLL, NCH vs. PLE) and their interaction were used as fixed factors; in the greenhouse experiment, the herbivory treatment (with three levels), the demethylation treatments (two levels) and their interaction were used as predictors. Significance of fixed effects and interactions were obtained by applying the ANOVA function from the R car package to fitted models (Fox & Weisberg, 2014).

#### Multivariate phenotype analysis

To test whether herbivory mediated any phenotypic modifications via epigenetic modifications, we employed multivariate analyses to appropriately consider a holistic phenotype. This approach aligns with the concept of phenotypic integration, which stands that natural selection and adaptation are inherently multivariate processes, acting on suites of functionally interconnected traits (Arnold, 2005; Blows, 2007). However, because of all traits were not measured in all individuals, we computed four different multivariate phenotypes: one with the three measures of individual reproductive fitness performance (N=15 individuals per treatment), other compiling all the phenological, growth and functional traits together (N=15 individuals per treatment), a phytohormonal phenotype (N=6 individuals per treatment) and last, one transcriptomic profile, composed by all genes from the transcriptome (N=6 individuals per treatment). Combining the specific traits for each of the four “phenotypes”, we first computed a multivariate dissimilarity matrix between each pair of the plants using Gower dissimilarity based on log-transformed and scaled trait values (i.e. centred by the mean and divided by standard deviation). Then, we analysed the phenotypic differences of the four multivariate phenotypes using a PERMANOVA (McArdle & Anderson, 2001), in which the two experimental factors (herbivory and demethylation treatments) and their interaction were used as predictors, estimating the significance value by 999 permutations. Only when necessary, post hoc pairwise comparisons among herbivory treatments were performed separately within each demethylation treatment using pairwise PERMANOVA on Gower distances; pairwiseAdonis R package (Martinez Arbizu, 2020) with Holm-adjusted p-values. Moreover, the homogeneity of variances between experimental groups was tested, although none of them significantly differed (results not shown). Additionally, although not shown in the main text (Fig. S2-S4), the effects of the two experimental factors and their interaction were further analysed individually on each of the traits using linear models.

#### Transcriptomic analysis

Moreover, to gain insight into specific effects of the mechanical herbivory and the application of saliva on the gene expression, as well as the effect of the demethylation, we performed a differential gene expression analysis using DESeq2 by fitting expression data to the formula “expression ∼ herbivory + demethylation + herbivory:demethylation”, after normalizing the fragment counts per gene using the DESeq2 median of ratios method (Love *et al*., 2014). The differential expression analysis involved specific comparisons between herbivory treatments: undamaged (UN) vs. mechanical herbivory (MH), and mechanical herbivory (MH) vs. herbivory with saliva (HS); and between demethylation treatments: control vs demethylated. For every tested comparison, a gene was considered a differentially expressed gene (DEG) when its false discovery rate (FDR, Benjamini & Hochberg, 1995) adjusted p-value was below 0.05. DEG sets from different comparisons were tested with a hypergeometric test to check whether the overlap between two sets was greater than expected by chance, using the phyper R function. A total of 15004 gene ontology (GO) terms associated to DEGs were retrieved from the *E. cicutarium* draft genome annotation files. GO term enrichment analysis was performed with topGO R package (Alexa *et al*., 2006) by comparing the GO terms from all expressed genes with those from the DEG sets, using the weighted Fisher’s exact test (FET) statistic. We analysed the gene sets generated by the differential expression analysis separated by up-regulation or down-regulation in each comparison. A GO term was considered enriched when the FDR adjusted value of the weighted FET was less than 0.05. When enriched GO term sets were large enough (hundreds), GO terms and their FDR values were analysed with REVIGO (Supek *et al*., 2011) to improve visualization, using a size adjustment of 0.7 and the whole UniProt database as reference.

#### Phenotypic selection

To identify the adaptive traits in each treatment and whether demethylation altered selection we additionally performed phenotypic selection analyses although the sample size fell below the recommended level (Kingsolver *et al*., 2012). For each trait and fitness component (the three measures of reproductive fitness and vegetative biomass as a proxy for growth), we fitted a linear model of relative fitness (fitness divided by the mean of its herbivory × demethylation treatment) on the trait (standardized within treatment) and its interactions with herbivory and demethylation treatments, dropping the three-way interaction when non-significant (P > 0.05). Trait × treatment interactions indicate that selection differs among treatments. P-values were corrected by false discovery rate (FDR; Benjamini & Hochberg, 1995) across traits, separately for each fitness component and model term (Table S1). The linear selection differential (i.e. the slope of relative fitness on the trait; S′; Lande & Arnold, 1983) was estimated for each trait and treatment with emtrends (emmeans; Lenth, 2017) and corrected by FDR (Table S2).

Complementing these formal tests, we visually assessed whether plasticity in response to herbivory is adaptive, and whether demethylation altered this outcome, by plotting each trait against each fitness component for each herbivory treatment in control and demethylated plants (Figs S5–S6). Plasticity is adaptive when the trait shift induced by herbivory follows the direction favoured by selection in the damaged environment (Ghalambor *et al*., 2007). Here, the shift is the horizontal displacement between undamaged and damaged plants and selection is the slope in damaged plants: plasticity is beneficial if both agree in sign, maladaptive if they oppose each other, and neutral if the slope is flat. Traits and fitness were kept in their original units to allow evaluating whether damaged plants, through plastic trait changes or shifts in selection, can compensate the fitness loss relative to undamaged plants.

## Results

### Global DNA methylation

In the field study, plants outside the herbivory exclusion had in average 3% lower global DNA methylation in leaves (ꭓ^2^ = 7.6, df = 1, p = 0.006; Fig. 1). Although the three study populations (NCH, PLE and PLL) differed in the average global DNA methylation level (ꭓ^2^ = 25.3, df = 2, p < 0.001; Fig. 1) they all got similar decrease in response to the herbivory (ꭓ^2^ = 3.3, df = 2, p = 0.20; non-significant herbivory:population interaction).

**Figure 1:**
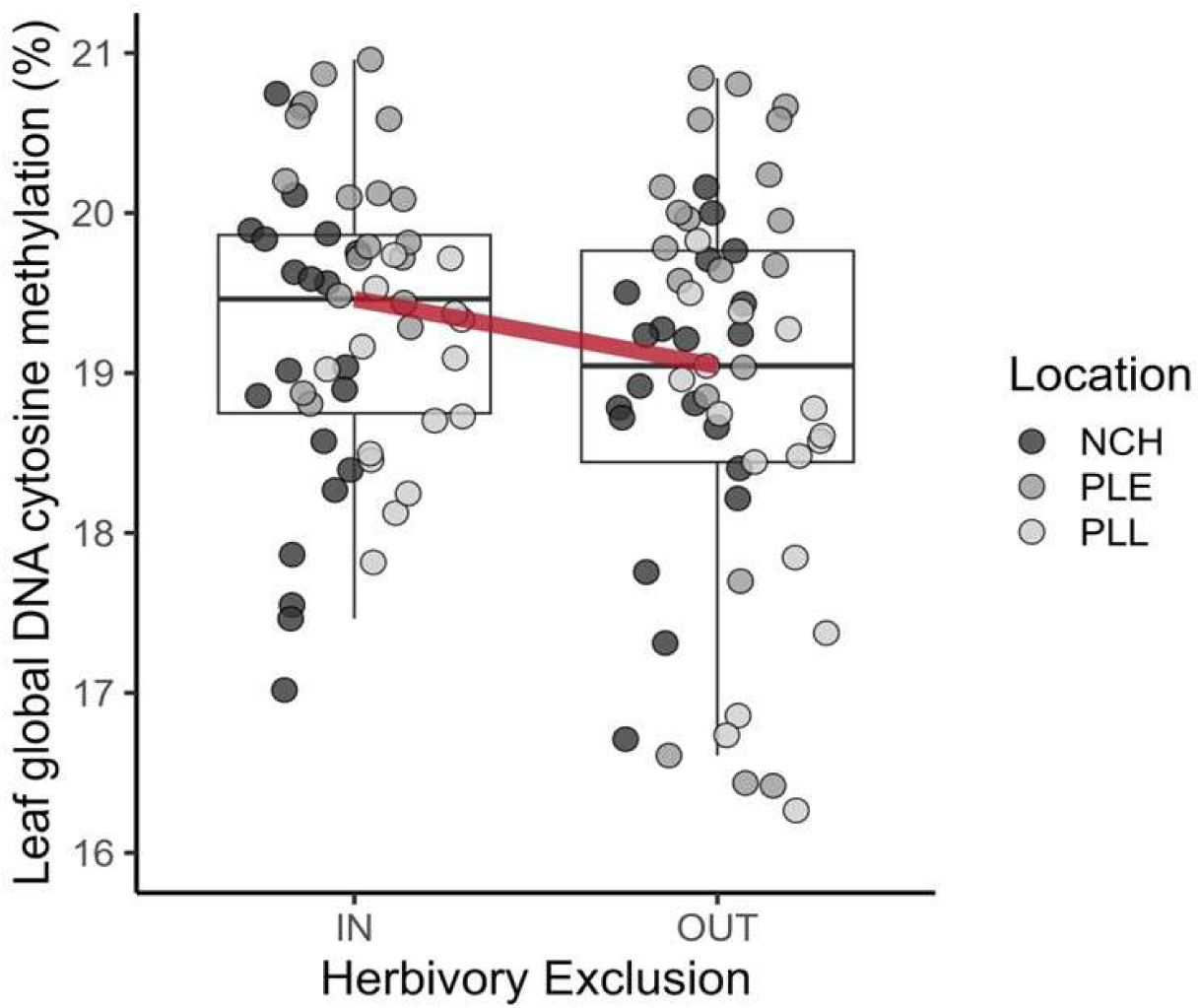
Effect of the ungulate herbivory-exclusion on leaf global DNA methylation of *Erodium cicutarium* plants growing in wild natural populations in the Sierras de Cazorla, Segura y Las Villas Natural Park. Each dot represents the average estimate per individual plant that were collected in or outside the exclusion zone (i.e. potentially not subjected or subjected to ungulate herbivory respectively). Colour-coded points indicate the three sampling locations: PLL—light grey, PLE—dark grey, NCH—black.

Similarly, in the greenhouse experiment with genetically similar plants, herbivory decreased the percentage of methylated DNA in leaves (χ^2^ = 16.5, df = 2, p < 0.001; Fig. 2). Compared to the undamaged plants, we found significantly reduced DNA methylation in both herbivory-damaged plants; the mechanical herbivory caused a 3.7% relative reduction (UN vs. MH Tukey post hoc test, p < 0.001), while the herbivory with saliva reached the 4.2% relative reduction for (UN vs. HS, p < 0.001), with no differences between the two herbivory treatments (MH vs. HS, p = 0.96). As expected, the demethylation treatment also decreased the global DNA methylation (χ^2^ = 5.58, df = 1, p = 0.018; Fig. 2). Individuals treated with 5-azaC had in average 2.4% lower methylation than control plants (t = −3.35, p < 0.001). Although demethylation seemed to be stronger in damaged individuals, there is no difference on the effect of the demethylation between herbivory treatments (ꭓ^2^ = 0.97, df = 2, p = 0.61; non-significant herbivory: demethylation interaction).

**Figure 2:**
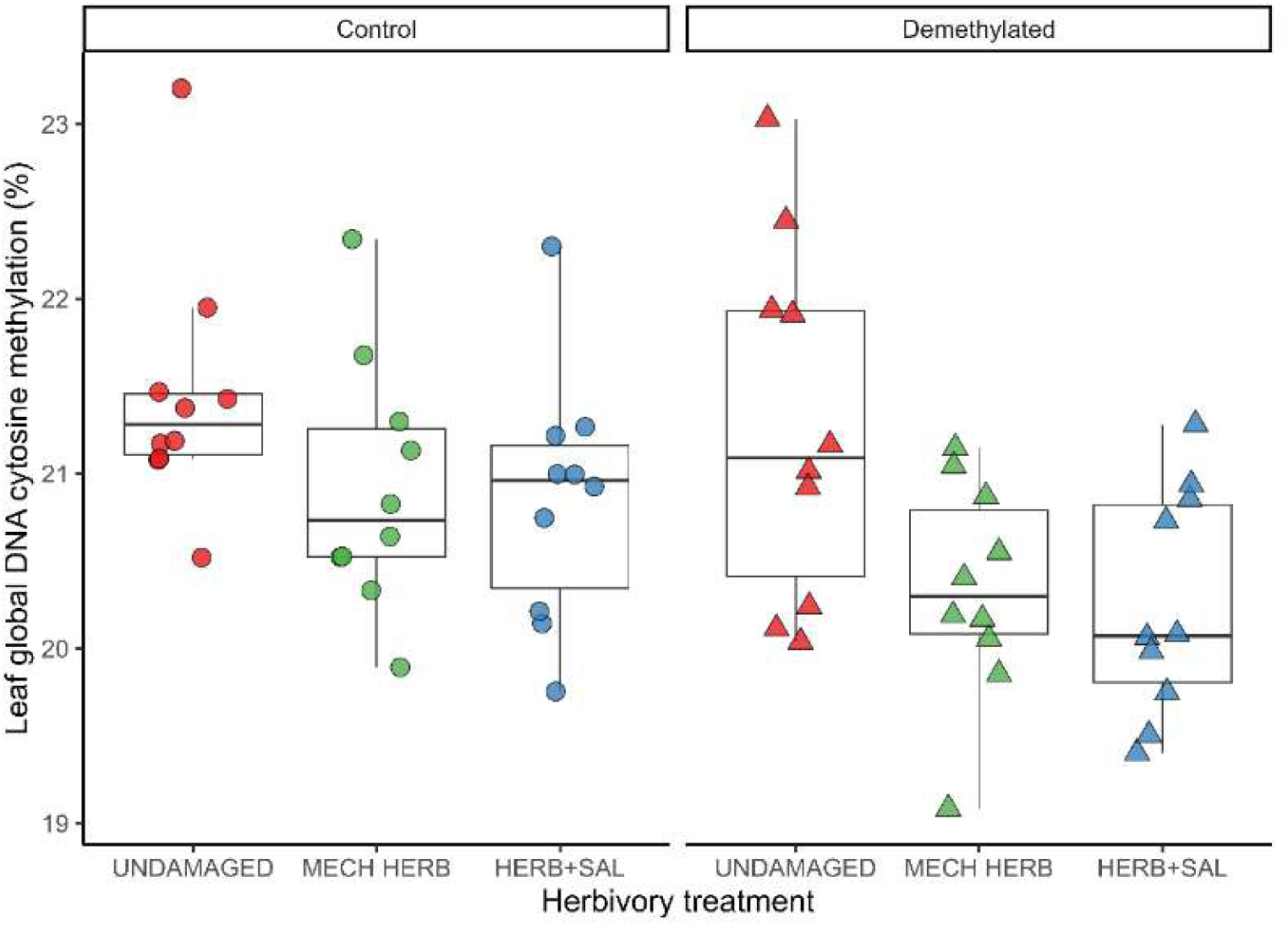
Effect of the herbivory and demethylation treatments on leaf global DNA methylation. Each point shows the average estimate per individual, with colours indicating herbivory treatment: red for undamaged individuals, green for mechanical herbivory, and blue for herbivory combined with ibex saliva. Shapes further distinguish groups, with triangles representing demethylated individuals and dots representing controls.

### Multivariate phenotype and performance

Overall, herbivory, no matter whether only mechanical or with addition of ibex saliva, had detrimental effects on reproduction (F = 8.82, df = 2, p = 0.001; Fig. 3A). Demethylation, however, did not influence any measure of individual reproductive fitness (F = 0.46, df = 1, p = 0.707; Fig. 3A). Compared with undamaged plants, herbivory decreased mainly reproductive investment: flower per inflorescences and decreased to some extent fruit and seed set (i.e. fruits per flower and seeds per fruit; Fig. 3A; Fig. S2).

**Figure 3:**
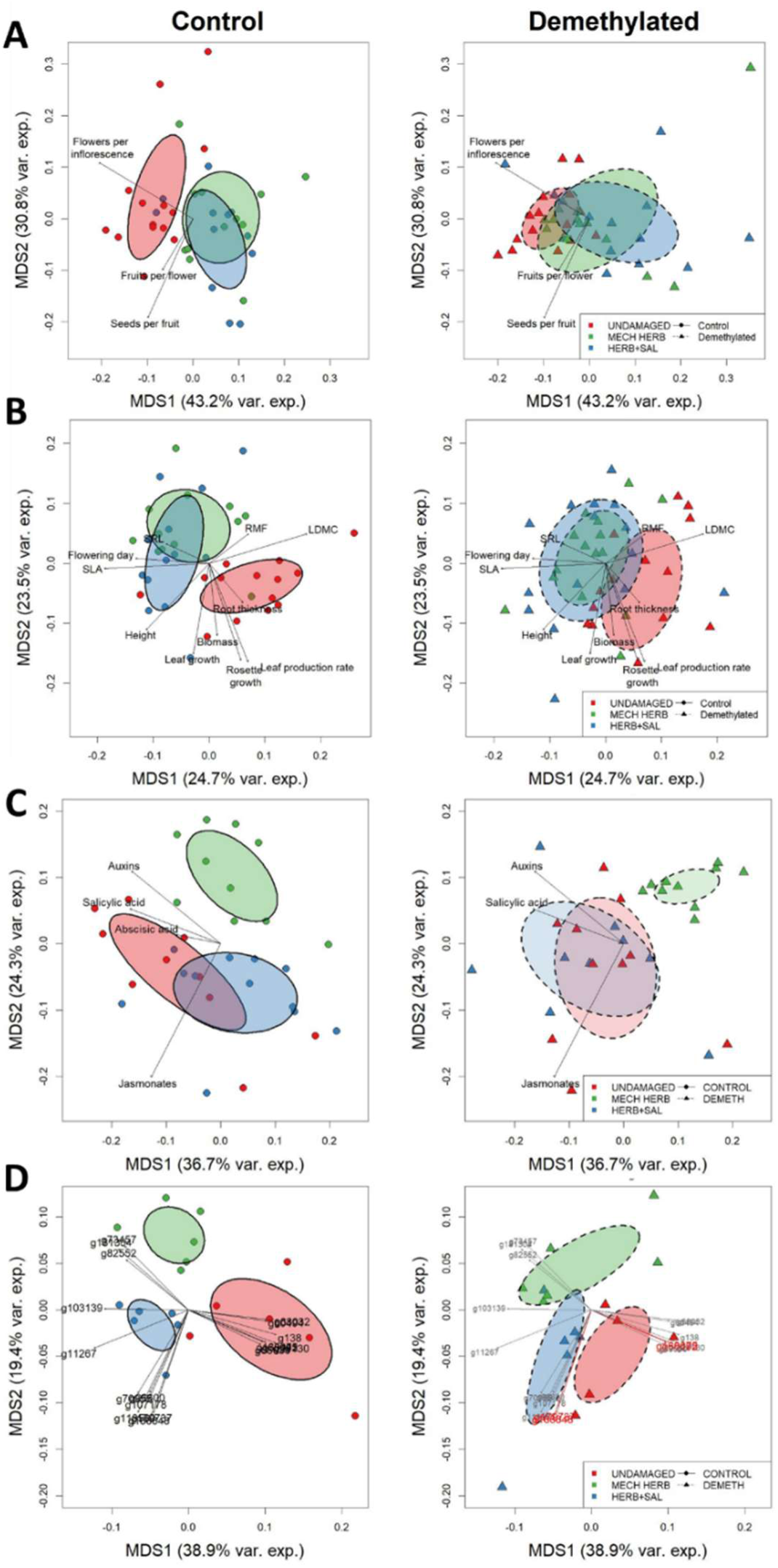
Graphical representation of individual phenotypes in a multidimensional scaling map (MDS) showing pairwise distances based on their A) reproductive fitness, B) phenological, growth and functional traits, C) phytohormones and D) gene expression for the control treatment (left column) and demethylated treatment (right column). Points show individual plants, color-coded by herbivory treatment (red: undamaged, green: mechanical herbivory, blue: herbivory with ibex saliva). Shaded ellipsoids indicate the SD for each treatment. Triangles with dashed lines represent demethylated individuals, while dots with solid lines represent controls. Ordination was conducted for all study individuals together however control and demethylated individuals are plotted separately to improve readability. Black arrows represent the traits used to build the multidimensional phenotype, with its direction and length proportional to the contribution and correlation strength of that variable to the ordination dimensions. In the right column of D), the differentially expressed genes from any of the possible combinations (g166648, g168075, g179737 and g60492) are represented in red.

Moreover, herbivory, regardless of the application of saliva, clearly segregated individuals into distinct functional phenotypes (F = 7.60, df = 2, p = 0.001; Fig. 3B), reflecting differences between treatments in phenology as well as in traits related with the resource-use strategy of the plant both above and belowground. Damaged plants were smaller and with slower phenology (slower growth and flowering). They also had a more acquisitive phenotype with more photosynthetic leaves (i.e. higher SLA, lower LDMC) and more absorptive roots (i.e. higher SRL), as well as higher biomass allocation into the roots (i.e. higher RMF) (Fig. 3B; Fig. S3). Moreover, at the end of the experiment, damaged plants with further application of saliva were generally bigger and taller than mechanical damaged plants (post-hoc test; F = 2.50, df = 1, p = 0.031). The application of the demethylation agent did not influence the functional phenotype (F = 0.46, df = 1, p = 0.845; Fig. 3B). Nonetheless, in demethylated plants the effect of the herbivory got blurred and decreased the phenotypic segregation between herbivory treatments towards the centre (Fig. 3B; Fig. S3). Although the phenotypic difference in demethylated plants between damaged and undamaged plants remained significant, differences among damaged plants were no longer significant. (i.e. mechanic vs saliva post-hoc: F = 1.84, p = 0.095). This pattern suggests that, although only close to significant (herbivory:demethylation interaction; F = 1.68, df = 2, p = 0.078), the functional phenotypic response to herbivory was partially controlled epigenetically via DNA methylation. (F = 7.60, df = 2, p = 0.001; Fig. 3B).

The phytohormonal phenotype of the plants, one month after the second herbivory induction, still differed between herbivory treatments (F = 9.67, df = 2, p = 0.001; Fig. 3C). In this case however, the mechanical herbivory treatment was the one that principally differed between the other two treatments. Mechanically damaged individuals had much lower jasmonates content than the rest (Fig. 3C, second axis which absorbed 24% of the variation). Regarding the other phytohormones analysed (Fig. 3C; which aggregated along the first axis absorbing the 37% of the variation) were also responsive to simulated herbivory, that is to mechanical and/or saliva application. While the mechanical herbivory decreased IAA, ABA and SA levels, the addition of saliva amplified the response and further decreased the content of these phytohormones, in comparation with undamaged plants (mechanical herbivory is situated between undamaged and saliva applied plants Fig. 3C; Fig. S4). Although demethylation did not influence the phytohormonal composition (F = 1.42, df = 1, p = 0.242; Fig. 3C), it did again alter the response to herbivory (F = 2.32, df = 2, p = 0.024; Fig. 3C) decreasing the phenotypic integration and segregation, specially, between undamaged and herbivory with saliva treatments. This result suggests that the hormonal regulation after herbivory is partially controlled by DNA methylation.

Finally, the transcriptomic profile produced very similar results to those described above, with greater sensitivity: the three herbivory treatments differed significantly from each other in the genes expressed (F = 3.39, df = 2, p = 0.001; Fig. 3D). While the first axis, which explained 38% of the variance, clearly differentiated damaged and undamaged plants, the second axis, with 20% of the variance, differentiated the mechanical herbivory from herbivory with saliva. In this case, demethylation not only altered the response to herbivory by further decreasing phenotypic integration and segregation (F = 1.45, df = 2, p = 0.024; Fig. 3D) but also affected gene expression itself (F = 1.66, df = 1, p = 0.024; Fig. 3D).

### Differential gene expression analysis and Gene ontology term enrichment analysis

Herbivory, whether purely mechanical or accompanied by saliva, triggered gene expression changes of similar magnitude, as indicated by the comparable number of DEGs (i.e. identified in the undamaged vs. mechanical herbivory and mechanical vs. saliva addition comparisons; 3847 and 3079 DEGs respectively; Fig. 4A), with roughly one third of these DEGs overlapping between treatments. In contrast, demethylated plants exhibited a markedly reduced transcriptional response, with only 188 and 547 DEGs detected in the same comparisons (Fig. 4A) and substantially fewer overlapping DEGs among herbivory treatments. Notably, about 25% of the DEGs of demethylated plants overlapped with those from control plants (Fig. 4A).

**Figure 4:**
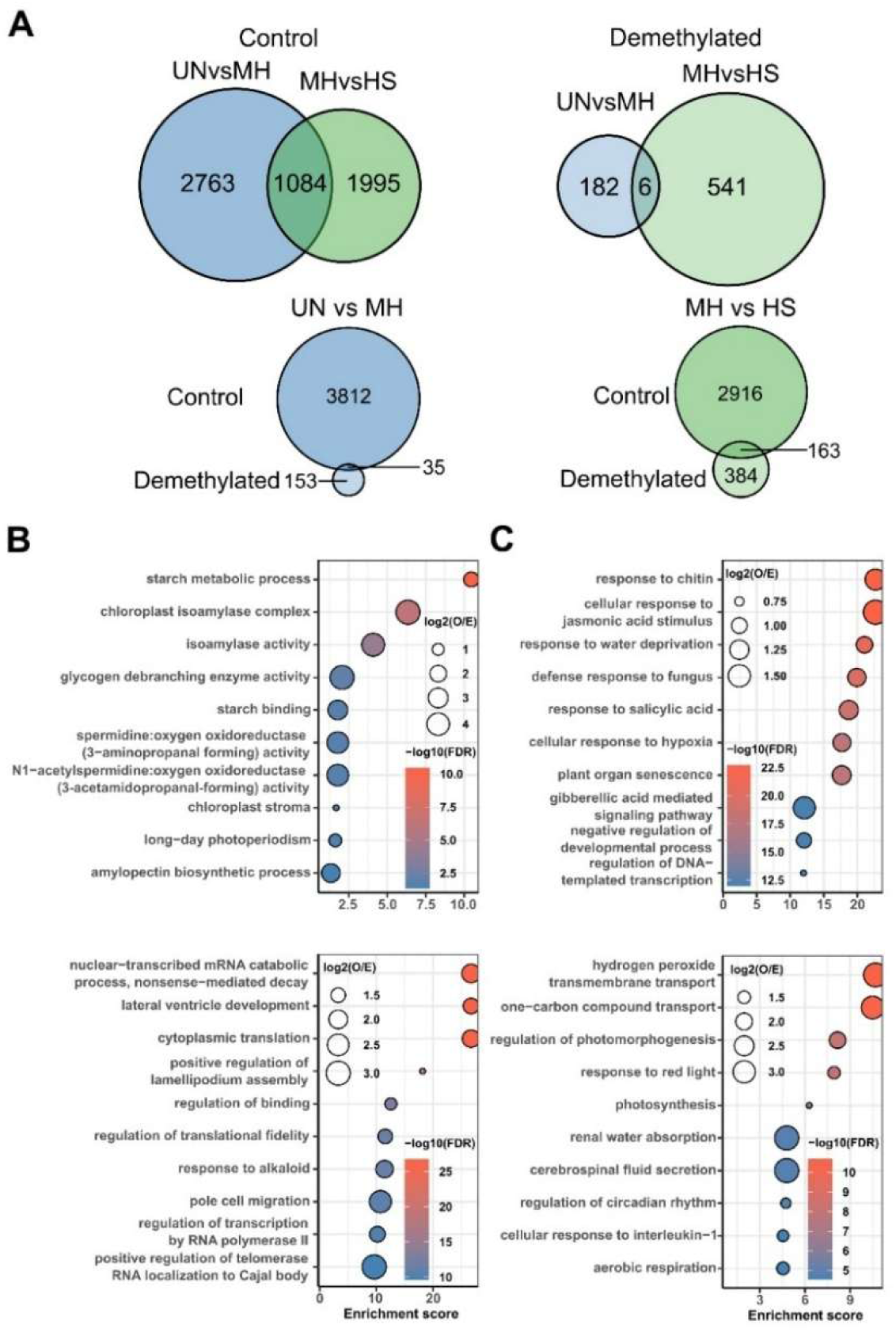
Transcriptome analysis of herbivory effects in *E. cicutarium*. A) Venn diagrams of the control (dark colors) and demethylated (light colors) Differentially Expressed Gene (DEG) sets from the comparisons undamaged vs. mechanical herbivory (UN vs MH) in green, and mechanical herbivory vs. herbivory with saliva (MH vs HS) in blue. Numbers represent the DEGs included in each category. B) Enriched GO terms, up regulated (top) and down regulated (bottom), by MH from the DEG set in the UN vs MH comparison. C) Enriched GO terms, up regulated (top) and down regulated (bottom), by HS from the DEG set in the MH vs HS comparison. Y-axis shows the enriched GO term names and x-axis shows the enrichment score of the GO term (the weighted Fisher’s test score). Circle size represents the fold enrichment of each term between the observed and expected counts in the DEG set (log2(O/E), and colour represents the negative base 10 logarithm of the adjusted P-value from the enrichment analysis (weighted false discovery rate: -log10(FDR)).

In control plants, the set of 3847 DEGs affected by mechanical herbivory (undamaged vs. mechanical herbivory comparison; 2013 down-regulated and 1834 up-regulated) was enriched in GO terms related to starch metabolism and chloroplast stroma localization among the up-regulated genes, and regulation of transcription and translation among the down-regulated ones (Fig. 4B). Interestingly, in the saliva addition treatment (1525 up- and 1554 down-regulated DEGs), GO terms related to defence responses, phytohormone response (jasmonic, salicylic, and gibberellic acids), and senescence were enriched (Fig. 4C). Finally, the transcriptional differences between control and demethylated plants were minimal, with only 73 DEGs detected (20 down- and 53 up-regulated by azacytidine), and GO enrichment analysis revealed terms associated with terpene metabolism exclusively among the down-regulated genes (Fig. S7).

### Phenotypic selection

Our models detected general trait-fitness relationships: such as that smaller plants with higher RMF have increased fruit set or plants with greater LDMC and lower global DNA methylation grow bigger and taller (Table S1-S2; Fig. S5-S6). However, significant trait × treatment interactions (Table S1) revealed that selection on some traits varied across herbivory treatments. In particular, selection on functional traits differed mainly between undamaged and damaged plants, whereas selection on phytohormones was mainly distinct for mechanically damaged plants only (Table S2; Fig. S6-S7). For example, bigger plants with lower RMF and SLA and more ABA were more successful (increased seed set) among undamaged plants, whereas in damaged plants, smaller size combined with higher SLA, greater root allocation (higher RMF) and lower ABA concentrations favoured seed production.These results on the functional traits in which the phenotypic shifts triggered by herbivory (i.e. trait changes or shifts in selection) match the direction of selection in damaged plants indicates the adaptive potential of the plasticity (Fig. S5-S6). Interestingly, in some cases the shifts in selection enabled damaged plants to reach similar fitness levels similar to those of undamaged ones. In addition, fitness–trait relationships were influenced by the demethylation treatment, generally being weaker in plants treated with 5-azaC than in controls (Table S1-S2; Fig. S5-S6). For example, while biomass and RMF significantly affected seed set in control plants, demethylated plants showed no such trait-dependent differences in seed production (Fig. S5).

## Discussion

This study provides, to our knowledge, the first evidence that wild nearby individuals with contrasted ungulate herbivory regimes differed in global DNA methylation, being higher in those protected from consumption. A similar result was found in a greenhouse experiment with full-sib individuals in which experimentally manipulated herbivory altered the genomic methylation signatures and the associated multidimensional phenotype, supporting an epigenetic component behind this plant-animal interaction (Alonso *et al*., 2019). In the sections that follow, we will discuss the phenotypic adjustments triggered by herbivory and how much they were altered using ungulate saliva and demethylation.

### Detrimental effects of herbivory on growth and reproductive performance

Although the two defoliation events applied to Erodium cicutarium at the rosette stage appeared to have little impact, since damaged plants were visually indistinguishable from controls three weeks later, they nonetheless reduced performance and fitness-related traits. Despite that none of the treated plants died, all grew more slowly and accumulated less biomass, which translated into delayed flowering and reduced reproductive fitness, including lower floral investment (fewer flowers per inflorescence) and reduced fruit and seed set. Despite these costs, seed production remained high. This is in line with the general tendency of plants to compensate for moderate herbivory (Trumble *et al*., 1993), and specifically with previous reports of growth and reproductive compensation in *E. cicutarium* (Kimball & Schiffman, 2003). Such compensatory capacity likely reflects the ruderal strategy of the species, which prioritizes rapid regrowth over defence (Grime *et al*., 1996; Bürli *et al*., 2023).

### Herbivory induces an acquisitive, root-allocating phenotype that supports tolerance

In our study, we found that herbivory triggered modifications in several structural and functional traits. First, after recovery, damaged *E. cicutarium* individuals allocated more biomass to roots than to aboveground tissues, in comparation to undamaged plants. Shifts in resource allocation (before and/or after the damage) are known to contribute to plant tolerance against herbivory (Stowe *et al*., 2000). In this species, which stores reserves in its taproot, such response appears to be adaptive and may also explain its capacity for rapid regrowth (Kimball & Schiffman, 2003). Because we only simulated damage to the aboveground tissues, we cannot determine however, whether this allocation pattern would have been maintained if herbivory had targeted other organs such as the roots. Interestingly, the observed pattern is consistent with our transcriptomic analysis (Fig. 4) in which genes related to storage carbohydrate metabolism, such as starch, were upregulated in damaged individuals.

Furthermore, damaged plants had more acquisitive leaf syndromes than undamaged ones after recovery, reflected in higher specific leaf area (SLA) and lower leaf dry matter content (LDMC). Although the production of more conservative leaves—characterized by higher LDMC, greater structural investment, and thus lower palatability and nutritional value—could be expected after herbivory because such leaves are more resistant to consumption (Grime *et al*., 1996; Pérez-Harguindeguy *et al*., 2013; Herrera & Bazaga, 2013), a more acquisitive leaf type (i.e., higher SLA) allows a higher net assimilation rate per unit of biomass invested and represents a more economical strategy to restore leaf area after defoliation (Meyer, 1998). Vertebrate herbivory has often been shown to favour plant communities and populations with more acquisitive leaf syndromes (Díaz *et al*., 2001; Cingolani *et al*., 2005; Gorné & Díaz, 2022) and to induce plastic responses towards this direction (Oesterheld & McNaughton, 1988; Meyer, 1998; Bråthen & Odasz-Albrigtsen, 2011). The rapid growth of inexpensive, highly photosynthetic but short-lived tissues, enhances tolerance—rather than resistance—by enabling faster recovery from damage and making the individual less susceptible to damage (Oesterheld & McNaughton, 1988; Stowe *et al*., 2000; Díaz *et al*., 2001; Cingolani *et al*., 2005). Additionally, by integrating the selection results with the analyses of trait plasticity, we conclude that the plastic response of increasing SLA in response to herbivory was adaptive, as higher SLA increased seed production in damaged plants reaching similar fitness values than those of undamaged plants (Fig. S5).

Moreover, we observed a similar shift toward a more acquisitive strategy in fine roots. Herbivory-induced plants developed thinner, more absorptive roots (higher proportion of fine roots and greater SRL) compared to undamaged individuals. This represents an adaptive phenotypic plasticity that enhances resource uptake and complements the aboveground acquisitive strategy. To our knowledge, this is the first evidence that herbivory also triggered qualitative adjustments in fine roots. Moreover, these results provide further support for the plant economics spectrum hypothesis, which proposes that root traits are aligned with leaf traits along a single dimension across species (Reich, 2014; Shen et al., 2019; Carmona et al., 2021).

### Saliva acts as a chemical elicitor of hormonal and transcriptomic responses

Although we expected the strongest phytohormone responses immediately after damage (Schäfer *et al*., 2011; Erb *et al*., 2012; Kant *et al*., 2015), in our study we analysed the main phytohormones one month after the second induction because our objective was to determine whether differences in hormonal composition persisted over time. Such long-lasting phytohormonal changes may underlie the memory (priming-type) of defence responses, potentially acting in combination with epigenetic mechanisms (Latzel *et al*., 2012; Arimura, 2021; Sobral *et al*., 2021).

Contrary to our expectation, mechanical damage decreased the levels of most phytohormones rather than increasing them, and saliva application further reduced their concentrations. We do not interpret this as a lack of response, but as a consequence of the timing of our measurements, which may have missed the initial peak and captured instead a later return towards baseline, with levels remaining lower in damaged plants. An alternative explanation is a growth–defence trade-off, in which declining hormone levels after induction reflect the cost of allocating resources to growth or regrowth (Züst & Agrawal, 2017), consistent with the life-history strategy of *E. cicutarium*. Beyond their role in eliciting defence responses, phytohormones also regulate source–sink relationships and resource allocation among organs (Kant *et al*., 2015), which could contribute to the patterns previously discussed.

Importantly, jasmonates, the primary mediators of herbivore defence, declined following mechanical damage, but increased upon exposure to wild goat saliva reaching levels comparable to those of undamaged plants. Consistently, transcriptomic analysis revealed an enrichment of GO terms associated with defence responses and phytohormone signalling pathways (including jasmonic acid), suggesting that, in addition to biosynthesis, sensitivity to these hormones might also have been activated by the addition of ibex saliva. This finding suggests that mammalian-specific elicitors in saliva can stimulate jasmonate biosynthesis, triggering a chemical response beyond that induced by mechanical damage alone (Schäfer *et al*., 2011; Ohse *et al*., 2017). Finally, not finding this transcriptomic pattern in demethylated plants (Fig. S8), suggest that the hormonal response is regulated epigenetically by DNA methylation.

### DNA methylation as mediator of the tolerance response to herbivory

The role of epigenetic mechanisms in plant-herbivore interactions remains poorly understood (Alonso et al., 2019). Some earlier work indicates that epigenetic variation shapes both morphological (Herrera & Bazaga, 2013; González et al., 2017; Troyee et al., 2022) and chemical (Latzel et al., 2012, 2020; Troyee et al., 2022) responses to herbivory. In the widespread annual *Erodium cicutarium*, we found that wild plants growing inside long-established (decades-old) ungulate exclosures had higher global DNA methylation in their leaves than neighbouring plants exposed to herbivory outside the exclosures. Our greenhouse herbivory experiment with full-sibling plants of this species gave consistent results, as did studies on other species (Troyee et al., 2022, 2023), indicating that herbivory consistently reduces global DNA methylation. Reduced global DNA methylation may affect plant responses to herbivory through several non-exclusive mechanisms (Alonso *et al*., 2019; Baduel *et al*., 2024). Loss of methylation in promoters and regulatory regions may derepress defence-related genes (e.g., jasmonate and salicylate signalling, secondary metabolite biosynthesis; Latzel et al., 2012; Erb et al., 2012), facilitating faster or stronger induction upon damage(Cooper & Ton, 2022), while a more permissive chromatin state could increase phenotypic plasticity (Herrera & Bazaga, 2013; Herman *et al*., 2014) and reactivate transposable elements, generating new regulatory variation (Latzel *et al*., 2023; Baduel *et al*., 2024) at the potential cost of genome stability.

In the greenhouse experiment, the demethylation treatment also reduced global DNA methylation, but its effects were neither simply additive nor beneficial, as it also impaired the normal functioning of the epigenetic machinery. Although demethylated plants still showed a detectable phenotypic response to herbivory, their phenotypic integration was reduced, with less divergence in induction, greater variability within the treatment, and weaker fitness–trait relationships (Morgan & Donohue, 2022). The detailed transcriptomic analyses provided the strongest corroboration of this pattern, with the weakest differentiation between herbivory treatments (Fig. 3D) and fewer transcriptional response (Fig. 4A) in demethylated plants. Together, these results suggest that the adaptive phenotypic, functional and hormonal responses to herbivory (i.e., inducible phenotypic tolerance) are modulated by epigenetic changes, partially mediated by DNA methylation. Nevertheless, these results should be interpreted cautiously, as they provide indirect evidence that epigenetic variation may regulate inducible phenotypic tolerance. To confirm and fully resolve how herbivory induces phenotypic responses, future studies should move beyond global DNA methylation and employ advanced methylome analyses to identify the specific loci and methylation patterns involved.

## Conclusions

Taken together, our results indicated that repeated experimental herbivory in *Erodium cicutarium* in addition to affecting the performance of the plants, induced extensive systemic phenotypic adjustments —from biochemical to functional traits—that enhance tolerance to herbivory and might have compensated the detrimental effect of the biomass removal on their fitness. Furthermore, we found that the application of the ungulate saliva triggered significant adjustments in the phytohormonal composition and the transcriptional response compared with mechanical damaged plant, for example in the sensitivity of the plants to phytohormones, thus revealing that ungulate saliva plays an important role in eliciting specific plant responses necessary to produce a full induction. Importantly, the reduced divergence between herbivory treatments observed in demethylated individuals suggests that these phenotypic adjustments in response to herbivory are at least partly regulated by changes in DNA methylation, leading to an overall reduction in global DNA methylation levels. Moreover, this epigenetic shift was consistent across both field and greenhouse conditions, reinforcing its robustness and ecological relevance. In a context where the significance of intraspecific phenotypic variability is increasingly recognized, our study highlights that epigenetically mediated phenotypic adjustments can have profound and diverse ecological implications for adaptation and potential microevolution in response to unpredictable biotic interactions.

## Acknowledgements

We thank Pilar Bazaga, Carlota Berbel, Aleksandra Zurowska, and Sariah Flynn for lab and greenhouse assistance, Paloma Prieto and staff members from the “Nava de San Pedro” Ibex Reference Center for providing the goat saliva, Javier Valverde for field assistance, Mónica Gutiérrez from the Laboratory of Chemical Ecology (LEQ-EBD) for carrying out the global DNA methylation analysis and the Plant Hormone Quantification Service of IBMCP (Valencia, Spain) for carrying out the hormone quantification. The study was financially supported by the Spanish Ministry of Science and Innovation, grant EPINTER (PID2019-104365GB-I00). Javier Puy was funded by grant FJC2020-042954-I from Spanish Ministry of Science and Innovation/MCIN/AEI/10.13039/501100011033 and the European Union NextGenerationEU/PRTR, and by grant DGP_POST_2024_00690 from the Junta de Andalucía (Consejería de Universidad, Investigación e Innovación; CUII), co-funded by the European Social Fund Plus (ESF+).

## Author contributions

JP, MM and CA conceived the idea and designed the research; JP and MM performed the experiments; JP and RMB analysed the data; JP wrote the first draft; CA provided resources, funding acquisition and project administration. All authors contributed substantially to revisions and gave final approval for publication.

## Data availability

The RNA-seq reads generated in this study have been deposited in the NCBI Sequence Read Archive under PRJNA1129331 proyect: accession numbers SRR29751793-SRR29751828. The normalized RNA-seq counts per each counts as well as the phenotypic, phytohormone and global DNA methylation datasets (field study and greenhouse experiment), together with the R scripts used for the analyses, are available in figshare: doi: 10.6084/m9.figshare.34249170.

## Notes

### Competing Interest Statement

The authors have declared no competing interest.

