## Supplementary Info for "Multilayer plastic responses to ungulate experimental herbivory: phenotypic, hormonal, transcriptomic and epigenetic changes in *Erodium cicutarium*"

### Supporting information

**Table S1**: Summary of the linear mixed model results for the selection effects of traits and the herbivory and demethylation treatments on four fitness measurements: reproductive investment, fruit set, seed set and vegetative biomass of *Erodium cicutarium*.

**Table S2**: Summary of the phenotypic selection differentials ($\beta'$), and their standard error of the combination of the three herbivory and two demethylation treatments for the three fitness variables.

**Figure S1**: Schematic representation of the greenhouse experimental design and traits measured of the offspring experiment.

**Fig. S2**: Effect of the herbivory and demethylation treatments on different vegetative performance and individual reproductive fitness measures.

**Fig. S3**: Effect of the herbivory and demethylation treatments on different vegetative functional traits.

**Fig. S4**: Effect of the herbivory and demethylation treatments on phytohormones.

**Fig. S5**: Trait–fitness relationships under herbivory and demethylation in Erodium cicutarium: functional traits on four fitness components

**Fig. S6**: Trait–fitness relationships under herbivory and demethylation treatments in Erodium cicutarium: phytohormones on four fitness components.

**Fig. S7**: Enriched GO terms in the comparison between control and demethylated plants.

**Fig. S8:** Enriched GO terms in the comparison between undamaged and mechanical herbivory, and between mechanical herbivory and herbivory with saliva in demethylated plants.

### Supporting Information

**Table S1**: Linear mixed model results for the selection effects of traits and the herbivory and demethylation treatments on four fitness estimates: no. flowers/inflorescence, fruit set, seed set and vegetative biomass of *Erodium cicutarium*. P values of the effect adjusted by BH-FDR for multiple testing are presented in bold in case of significant.

| | | **Reprod. investment (flowers/inflorescence)** | | | | **Fruit set (fruits/flowers)** | | | | **Seed set (seeds/ovules)** | | | | **Vegetative biomass** | | | |
|---|---|---|---|---|---|---|---|---|---|---|---|---|---|---|---|---|---|
| **TRAIT** | variable | Df | Sum Sq | F value | P adj. | Df | Sum Sq | F value | P adj. | Df | Sum Sq | F value | P adj. | Df | Sum Sq | F value | P adj. |
| **Height** | Trait | 1 | 0.001 | 0.118 | 0.976 | 1 | 0.047 | 0.653 | 0.506 | 1 | 0.077 | 1.796 | 0.473 | 1 | 0.414 | 13.419 | **0.002** |
| | Trait:Herbivory | 2 | 0.009 | 0.602 | 0.565 | 2 | 0.210 | 1.457 | 0.410 | 2 | 0.233 | 2.712 | 0.219 | 2 | 0.097 | 1.568 | 0.473 |
| | Trait:Demethylation | 1 | 0.001 | 0.079 | 0.875 | 1 | 0.000 | 0.000 | 0.990 | 1 | 0.024 | 0.554 | 0.930 | 1 | 0.003 | 0.094 | 0.928 |
| | T:H:D | | | | | | | | | | | | | | | | |
| | Residuals | 79 | 0.600 | | | 79 | 5.678 | | | 75 | 3.218 | | | 79 | 2.437 | | |
| **Biomass** | Trait | 1 | 0.052 | 7.643 | **0.078** | 1 | 0.957 | 15.918 | **0.001** | 1 | 0.010 | 0.283 | 0.836 | | | | |
| | Trait:Herbivory | 2 | 0.017 | 1.235 | 0.509 | 2 | 0.226 | 1.883 | 0.318 | 2 | 0.322 | 4.358 | **0.065** | | | | |
| | Trait:Demethylation | 1 | 0.000 | 0.027 | 0.875 | 1 | 0.000 | 0.000 | 0.990 | 1 | 0.004 | 0.117 | 0.930 | | | | |
| | T:H:D | | | | | | | | | 2 | 0.516 | 6.986 | **0.005** | | | | |
| | Residuals | 79 | 0.542 | | | 79 | 4.751 | | | 73 | 2.698 | | | | | | |
| **LDMC** | Trait | 1 | 0.000 | 0.007 | 0.996 | 1 | 0.336 | 4.829 | **0.076** | 1 | 0.061 | 1.352 | 0.497 | 1 | 0.233 | 7.240 | **0.024** |
| | Trait:Herbivory | 2 | 0.031 | 2.150 | 0.397 | 2 | 0.039 | 0.278 | 0.827 | 2 | 0.120 | 1.339 | 0.293 | 2 | 0.135 | 2.086 | 0.360 |
| | Trait:Demethylation | 1 | 0.017 | 2.358 | 0.515 | 1 | 0.057 | 0.816 | 0.990 | 1 | 0.002 | 0.035 | 0.930 | 1 | 0.035 | 1.085 | 0.576 |
| | T:H:D | | | | | | | | | | | | | | | | |
| | Residuals | 79 | 0.564 | | | 79 | 5.503 | | | 75 | 3.369 | | | 79 | 2.548 | | |
| **SLA** | Trait | 1 | 0.003 | 0.424 | 0.886 | 1 | 0.015 | 0.200 | 0.716 | 1 | 0.000 | 0.004 | 0.995 | 1 | 0.025 | 0.695 | 0.559 |
| | Trait:Herbivory | 2 | 0.017 | 1.234 | 0.509 | 2 | 0.128 | 0.876 | 0.505 | 2 | 0.170 | 1.892 | 0.293 | 2 | 0.021 | 0.303 | 0.814 |
| | Trait:Demethylation | 1 | 0.042 | 5.990 | 0.199 | 1 | 0.007 | 0.098 | 0.990 | 1 | 0.003 | 0.075 | 0.930 | 1 | 0.119 | 3.363 | 0.387 |
| | T:H:D | | | | | | | | | | | | | | | | |
| | Residuals | 79 | 0.549 | | | 79 | 5.784 | | | 75 | 3.377 | | | 79 | 2.786 | | |
| **RMF** | Trait | 1 | 0.002 | 0.226 | 0.954 | 1 | 0.885 | 14.648 | **0.001** | 1 | 0.026 | 0.676 | 0.709 | 1 | 0.407 | 14.715 | **0.001** |
| | Trait:Herbivory | 2 | 0.027 | 1.840 | 0.397 | 2 | 0.236 | 1.957 | 0.318 | 2 | 0.638 | 8.309 | **0.003** | 2 | 0.228 | 4.122 | **0.076** |
| | Trait:Demethylation | 1 | 0.000 | 0.045 | 0.875 | 1 | 0.039 | 0.645 | 0.990 | 1 | 0.008 | 0.212 | 0.930 | 1 | 0.134 | 4.850 | 0.336 |
| | T:H:D | | | | | | | | | | | | | | | | |
| | Residuals | 79 | 0.582 | | | 79 | 4.774 | | | 75 | 2.879 | | | 79 | 2.183 | | |
| **SRL** | Trait | 1 | 0.000 | 0.001 | 0.996 | 1 | 0.169 | 2.583 | 0.219 | 1 | 0.000 | 0.000 | 0.995 | 1 | 0.012 | 0.337 | 0.608 |
| | Trait:Herbivory | 2 | 0.014 | 0.903 | 0.527 | 2 | 0.316 | 2.411 | 0.318 | 2 | 0.129 | 1.442 | 0.293 | 2 | 0.031 | 0.431 | 0.796 |
| | Trait:Demethylation | 1 | 0.000 | 0.025 | 0.875 | 1 | 0.265 | 4.044 | 0.443 | 1 | 0.056 | 1.251 | 0.930 | 1 | 0.026 | 0.718 | 0.627 |
| | T:H:D | | | | | | | | | | | | | | | | |
| | Residuals | 79 | 0.597 | | | 79 | 5.183 | | | 75 | 3.366 | | | 79 | 2.881 | | |
| **Flowering Day** | Trait | 1 | 0.016 | 2.202 | 0.425 | 1 | 0.154 | 2.370 | 0.219 | 1 | 0.256 | 6.666 | 0.123 | 1 | 0.041 | 1.126 | 0.459 |
| | Trait:Herbivory | 2 | 0.028 | 1.968 | 0.397 | 2 | 0.507 | 3.890 | 0.147 | 2 | 0.112 | 1.452 | 0.293 | 2 | 0.054 | 0.749 | 0.788 |
| | Trait:Demethylation | 1 | 0.005 | 0.691 | 0.875 | 1 | 0.130 | 1.996 | 0.647 | 1 | 0.012 | 0.311 | 0.930 | 1 | 0.000 | 0.006 | 0.960 |
| | T:H:D | | | | | | | | | 2 | 0.370 | 4.813 | **0.016** | | | | |
| | Residuals | 79 | 0.562 | | | 79 | 5.144 | | | 73 | 2.802 | | | 79 | 2.856 | | |
| **ABA** | Trait | 1 | 0.007 | 0.717 | 0.808 | 1 | 0.442 | 5.107 | **0.076** | 1 | 0.005 | 0.242 | 0.836 | 1 | 0.169 | 5.277 | **0.064** |
| | Trait:Herbivory | 2 | 0.011 | 0.582 | 0.565 | 2 | 0.006 | 0.035 | 0.965 | 2 | 0.678 | 18.090 | **<0.001** | 2 | 0.285 | 4.445 | **0.076** |
| | Trait:Demethylation | 1 | 0.010 | 1.009 | 0.875 | 1 | 0.004 | 0.041 | 0.990 | 1 | 0.002 | 0.110 | 0.930 | 1 | 0.034 | 1.049 | 0.576 |
| | T:H:D | | | | | | | | | 2 | 0.185 | 4.936 | **0.016** | | | | |
| | Residuals | 29 | 0.286 | | | 29 | 2.507 | | | 25 | 0.468 | | | 29 | 0.930 | | |
| **JA** | Trait | 1 | 0.060 | 6.971 | **0.078** | 1 | 0.119 | 1.353 | 0.339 | 1 | 0.004 | 0.086 | 0.926 | 1 | 0.025 | 0.553 | 0.566 |
| | Trait:Herbivory | 2 | 0.018 | 1.050 | 0.527 | 2 | 0.230 | 1.309 | 0.428 | 2 | 0.130 | 1.575 | 0.293 | 2 | 0.006 | 0.072 | 0.931 |
| | Trait:Demethylation | 1 | 0.029 | 3.393 | 0.452 | 1 | 0.019 | 0.219 | 0.990 | 1 | 0.000 | 0.008 | 0.930 | 1 | 0.000 | 0.003 | 0.960 |
| | T:H:D | | | | | | | | | | | | | | | | |
| | Residuals | 30 | 0.259 | | | 30 | 2.633 | | | 28 | 1.157 | | | 30 | 1.358 | | |
| **IAA** | Trait | 1 | 0.014 | 1.491 | 0.556 | 1 | 0.003 | 0.031 | 0.860 | 1 | 0.196 | 5.421 | 0.123 | 1 | 0.011 | 0.269 | 0.608 |
| | Trait:Herbivory | 2 | 0.058 | 3.223 | 0.397 | 2 | 0.215 | 1.181 | 0.428 | 2 | 0.128 | 1.768 | 0.293 | 2 | 0.041 | 0.486 | 0.796 |
| | Trait:Demethylation | 1 | 0.001 | 0.115 | 0.875 | 1 | 0.017 | 0.183 | 0.990 | 1 | 0.002 | 0.051 | 0.930 | 1 | 0.100 | 2.383 | 0.488 |
| | T:H:D | | | | | | | | | | | | | | | | |
| | Residuals | 30 | 0.272 | | | 30 | 2.737 | | | 28 | 1.014 | | | 30 | 1.263 | | |
| **SA** | Trait | 1 | 0.040 | 4.353 | 0.182 | 1 | 0.127 | 2.059 | 0.242 | 1 | 0.181 | 5.172 | 0.123 | 1 | 0.127 | 4.632 | **0.073** |
| | Trait:Herbivory | 2 | 0.047 | 2.526 | 0.397 | 2 | 0.731 | 5.932 | **0.081** | 2 | 0.101 | 1.445 | 0.293 | 2 | 0.458 | 8.353 | **0.014** |
| | Trait:Demethylation | 1 | 0.002 | 0.192 | 0.875 | 1 | 0.212 | 3.431 | 0.443 | 1 | 0.027 | 0.764 | 0.930 | 1 | 0.039 | 1.440 | 0.576 |
| | T:H:D | | | | | | | | | | | | | | | | |
| | Residuals | 30 | 0.278 | | | 30 | 1.850 | | | 28 | 0.982 | | | 30 | 0.823 | | |
| **% Methylation** | Trait | 1 | 0.000 | 0.000 | 0.996 | 1 | 0.407 | 5.542 | **0.076** | 1 | 0.066 | 1.710 | 0.473 | 1 | 0.582 | 17.872 | **<0.001** |
| | Trait:Herbivory | 2 | 0.012 | 0.835 | 0.527 | 2 | 0.285 | 1.945 | 0.318 | 2 | 0.091 | 1.179 | 0.316 | 2 | 0.045 | 0.699 | 0.788 |
| | Trait:Demethylation | 1 | 0.001 | 0.121 | 0.875 | 1 | 0.005 | 0.069 | 0.990 | 1 | 0.028 | 0.725 | 0.930 | 1 | 0.008 | 0.249 | 0.852 |
| | T:H:D | | | | | | | | | | | | | | | | |
| | Residuals | 55 | 0.381 | | | 55 | 4.034 | | | 51 | 1.962 | | | 55 | 1.790 | | |

**Table S2**: Phenotypic selection differentials (S'), and their standard error of the combination of the three herbivory and two demethylation treatments for the three fitness variables. Significant (*FDR p* adj< 0.05) are in bold.

| | **CONTROL** | | | | | | **DEMETHYLATED** | | | | | |
|---|---|---|---|---|---|---|---|---|---|---|---|---|
| | **UN** | | **MH** | | **HS** | | **UN** | | **MH** | | **HS** | |
| | S' | SE | S' | SE | S' | SE | S' | SE | S' | SE | S' | SE |
| **Reproduct. investment (#flow/inflo)** | | | | | | | | | | | | |
| Height | -0.002 | 0.02 | 0.022 | 0.021 | 0 | 0.02 | -0.008 | 0.019 | 0.017 | 0.019 | -0.005 | 0.019 |
| Biomass | 0.008 | 0.019 | 0.021 | 0.017 | **0.05** | **0.02** | 0.003 | 0.019 | 0.016 | 0.018 | **0.046** | **0.018** |
| LDMC | 0.032 | 0.016 | -0.012 | 0.02 | 0.011 | 0.019 | 0.007 | 0.019 | -0.038 | 0.02 | -0.014 | 0.017 |
| SLA | -0.033 | 0.019 | 0.001 | 0.02 | -0.023 | 0.019 | 0.014 | 0.018 | **0.047** | **0.019** | 0.023 | 0.019 |
| RMF | -0.002 | 0.019 | 0.014 | 0.02 | -0.031 | 0.02 | 0.002 | 0.019 | 0.018 | 0.019 | -0.027 | 0.019 |
| SRL | 0 | 0.02 | -0.018 | 0.021 | 0.014 | 0.02 | 0.003 | 0.019 | -0.015 | 0.019 | 0.017 | 0.019 |
| Flower. day | 0.004 | 0.019 | 0.012 | 0.02 | -0.032 | 0.02 | -0.012 | 0.019 | -0.004 | 0.019 | -0.048 | 0.019 |
| ABA | 0.005 | 0.037 | 0.03 | 0.04 | -0.021 | 0.037 | -0.032 | 0.037 | -0.008 | 0.04 | -0.059 | 0.037 |
| JA | 0.008 | 0.035 | -0.047 | 0.034 | -0.003 | 0.034 | -0.055 | 0.036 | **-0.111** | **0.034** | -0.067 | 0.034 |
| IAA | -0.025 | 0.035 | -0.082 | 0.035 | 0.03 | 0.035 | -0.013 | 0.035 | -0.07 | 0.035 | 0.042 | 0.037 |
| SA | 0.015 | 0.038 | -0.082 | 0.035 | -0.016 | 0.035 | 0 | 0.036 | **-0.098** | **0.035** | -0.032 | 0.035 |
| % Methyl | -0.003 | 0.023 | -0.023 | 0.023 | 0.013 | 0.023 | 0.005 | 0.023 | -0.015 | 0.023 | 0.021 | 0.023 |
| **Fruit set** | | | | | | | | | | | | |
| Height | 0.034 | 0.06 | -0.016 | 0.064 | -0.091 | 0.062 | 0.032 | 0.059 | -0.017 | 0.06 | -0.093 | 0.06 |
| Biomass | -0.036 | 0.055 | **-0.151** | **0.058** | **-0.148** | **0.057** | -0.037 | 0.054 | **-0.152** | **0.055** | -0.149 | 0.055 |
| LDMC | 0.021 | 0.06 | 0.068 | 0.063 | 0.023 | 0.061 | 0.075 | 0.058 | **0.122** | **0.059** | 0.077 | 0.059 |
| SLA | 0.008 | 0.061 | -0.059 | 0.064 | 0.038 | 0.063 | -0.011 | 0.06 | -0.078 | 0.061 | 0.019 | 0.06 |
| RMF | 0.02 | 0.055 | 0.153 | 0.058 | 0.078 | 0.057 | 0.065 | 0.054 | **0.198** | **0.055** | 0.123 | 0.055 |
| SRL | -0.011 | 0.058 | -0.045 | 0.061 | 0.104 | 0.059 | -0.128 | 0.057 | **-0.162** | **0.057** | -0.013 | 0.057 |
| Flower. day | 0.092 | 0.058 | -0.102 | 0.06 | 0.002 | 0.059 | 0.01 | 0.056 | -0.184 | 0.057 | -0.08 | 0.057 |
| ABA | -0.114 | 0.108 | -0.094 | 0.118 | -0.131 | 0.108 | -0.136 | 0.108 | -0.117 | 0.118 | -0.154 | 0.108 |
| JA | -0.177 | 0.11 | 0.029 | 0.109 | -0.128 | 0.109 | -0.126 | 0.116 | 0.081 | 0.109 | -0.076 | 0.109 |
| IAA | -0.144 | 0.111 | 0.063 | 0.111 | -0.017 | 0.112 | -0.096 | 0.111 | 0.111 | 0.111 | 0.031 | 0.118 |
| SA | -0.127 | 0.097 | 0.199 | 0.091 | -0.15 | 0.091 | 0.045 | 0.092 | **0.37** | **0.091** | 0.021 | 0.091 |
| % Methyl | 0.039 | 0.074 | 0.051 | 0.074 | **0.199** | **0.074** | 0.02 | 0.074 | 0.031 | 0.074 | 0.18 | 0.074 |
| **Seed set** | | | | | | | | | | | | |
| Height | -0.06 | 0.047 | **-0.124** | **0.051** | 0.016 | 0.049 | -0.023 | 0.046 | -0.088 | 0.053 | 0.052 | 0.047 |
| Biomass | **0.156** | **0.053** | **-0.209** | **0.058** | 0.007 | 0.065 | -0.058 | 0.051 | -0.012 | 0.059 | 0.028 | 0.059 |
| LDMC | 0.069 | 0.048 | 0.03 | 0.053 | -0.027 | 0.05 | 0.078 | 0.047 | 0.039 | 0.056 | -0.017 | 0.048 |
| SLA | -0.058 | 0.048 | 0.037 | 0.052 | 0.046 | 0.05 | -0.071 | 0.047 | 0.023 | 0.052 | 0.033 | 0.048 |
| RMF | **-0.136** | **0.044** | 0.089 | 0.047 | -0.027 | 0.047 | **-0.115** | **0.044** | **0.11** | **0.046** | -0.006 | 0.044 |
| SRL | 0.018 | 0.048 | -0.084 | 0.051 | -0.031 | 0.051 | 0.074 | 0.047 | -0.029 | 0.049 | 0.024 | 0.048 |
| Flower. day | **-0.161** | **0.054** | -0.115 | 0.059 | 0.045 | 0.057 | 0.042 | 0.052 | -0.144 | 0.079 | -0.08 | 0.053 |

| | | | | | | | | | | | | |
|---|---|---|---|---|---|---|---|---|---|---|---|---|
| ABA | **0.311** | **0.061** | **-0.271** | **0.068** | -0.037 | 0.061 | 0.11 | 0.061 | -0.062 | 0.07 | -0.048 | 0.061 |
| JA | 0.05 | 0.076 | -0.111 | 0.077 | 0.026 | 0.075 | 0.043 | 0.081 | -0.118 | 0.084 | 0.019 | 0.075 |
| IAA | **0.162** | **0.07** | 0.004 | 0.071 | 0.053 | 0.071 | **0.179** | **0.07** | 0.021 | 0.074 | 0.069 | 0.075 |
| SA | 0.093 | 0.076 | **0.206** | **0.075** | 0.073 | 0.071 | 0.026 | 0.071 | 0.139 | 0.093 | 0.006 | 0.071 |
| % Methyl | 0.03 | 0.054 | 0.05 | 0.054 | -0.053 | 0.059 | 0.077 | 0.054 | 0.098 | 0.055 | -0.006 | 0.058 |
| **Biomass** | | | | | | | | | | | | |
| Height | 0.069 | 0.04 | 0.042 | 0.042 | **0.127** | **0.041** | 0.056 | 0.039 | 0.03 | 0.039 | **0.114** | **0.039** |
| LDMC | 0.017 | 0.041 | -0.031 | 0.043 | -0.083 | 0.042 | -0.026 | 0.04 | -0.073 | 0.04 | **-0.126** | **0.04** |
| SLA | -0.023 | 0.042 | -0.047 | 0.045 | -0.004 | 0.043 | 0.055 | 0.042 | 0.031 | 0.042 | 0.074 | 0.042 |
| RMF | -0.046 | 0.038 | **-0.132** | **0.039** | **-0.177** | **0.038** | 0.038 | 0.037 | -0.049 | 0.037 | **-0.093** | **0.037** |
| SRL | -0.018 | 0.043 | 0.021 | 0.045 | -0.024 | 0.044 | 0.019 | 0.042 | 0.058 | 0.043 | 0.013 | 0.042 |
| Flower. day | 0.019 | 0.043 | 0.06 | 0.045 | -0.004 | 0.044 | 0.016 | 0.042 | 0.057 | 0.043 | -0.007 | 0.042 |
| ABA | 0.035 | 0.066 | **0.271** | **0.072** | 0.063 | 0.066 | -0.035 | 0.066 | **0.202** | **0.072** | -0.006 | 0.066 |
| JA | 0.009 | 0.079 | 0.038 | 0.078 | 0.044 | 0.078 | 0.005 | 0.083 | 0.034 | 0.078 | 0.04 | 0.078 |
| IAA | 0.13 | 0.075 | 0.049 | 0.075 | 0.048 | 0.076 | 0.013 | 0.075 | -0.069 | 0.075 | -0.07 | 0.08 |
| SA | -0.023 | 0.065 | **-0.276** | **0.061** | -0.006 | 0.061 | 0.051 | 0.062 | **-0.202** | **0.061** | 0.068 | 0.061 |
| % Methyl | -0.066 | 0.049 | **-0.132** | **0.049** | -0.076 | 0.049 | -0.091 | 0.049 | **-0.157** | **0.049** | **-0.101** | **0.049** |

36

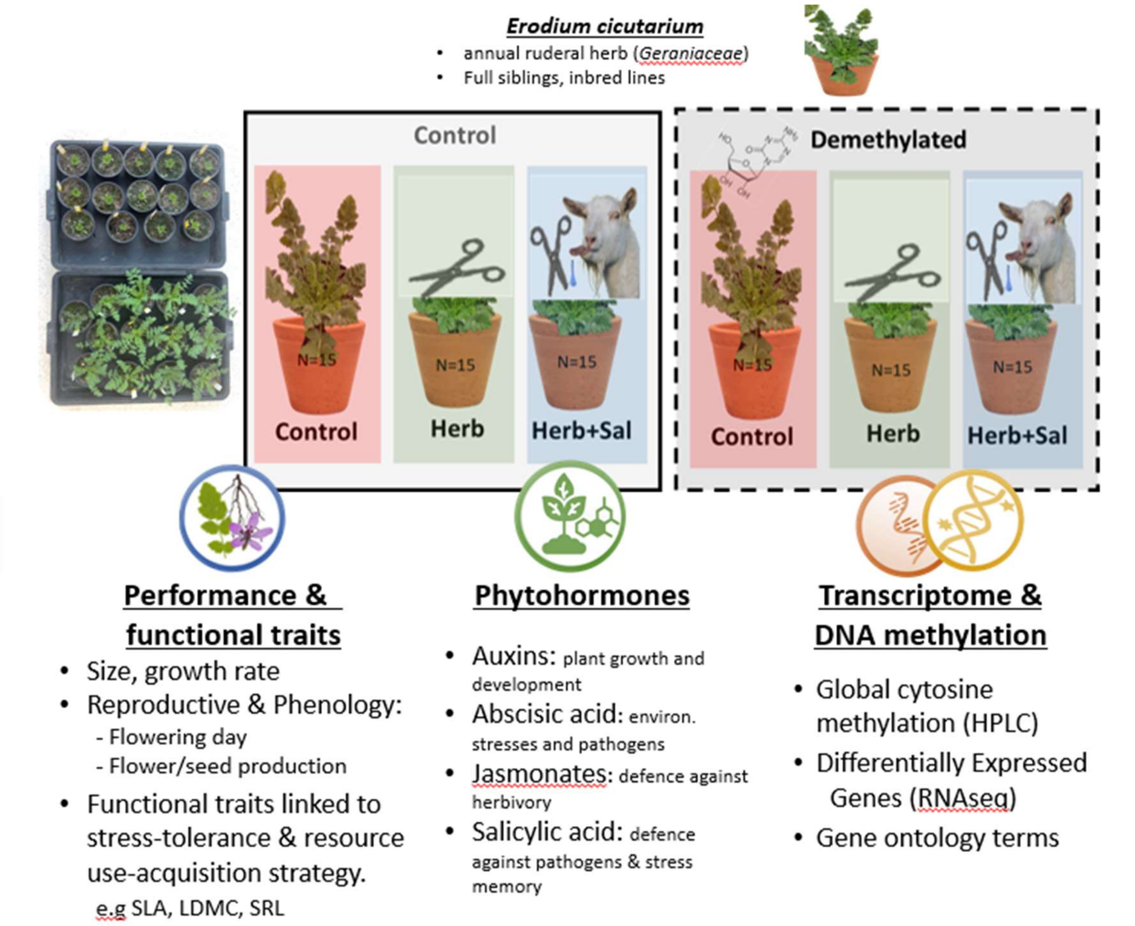


**Figure S1**: Schematic representation of the greenhouse experimental design and traits measured of the offspring experiment.

38 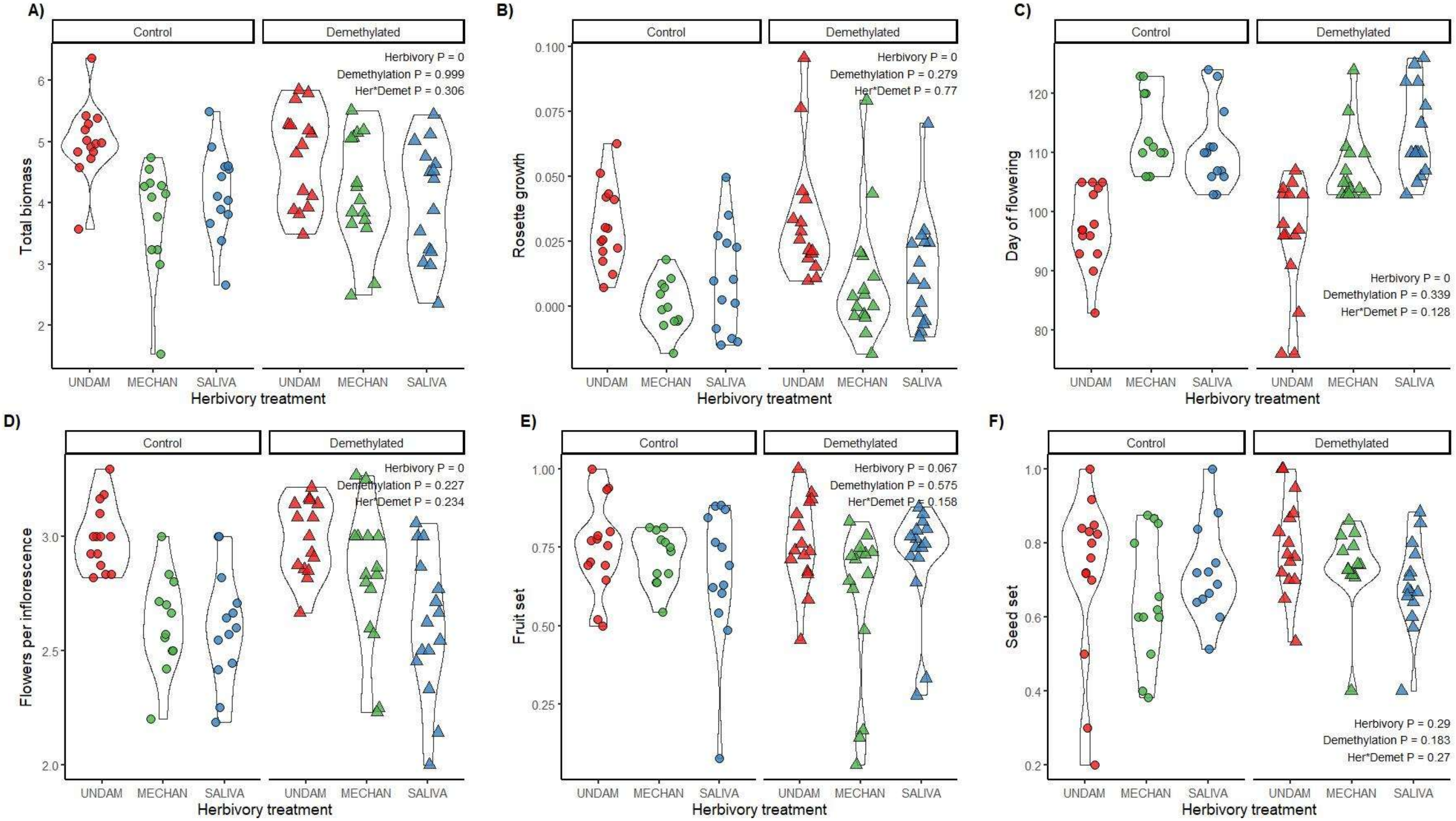


**Figure S2**: Effect of the herbivory and demethylation treatments on different vegetative performance and individual reproductive fitness measures: a) total plant biomass, b) rosette growth, c) day of flowering, d) flowers per inflorescence, e) fruit set, f) seed set. Kernel density plots are presented as lines outlining the boxplot, with coloured points showing individual plant traits, color-coded by herbivory treatment (red: undamaged, green: mechanical herbivory, blue: herbivory with ibex saliva) and shapes distinguishing demethylation treatment (triangles: demethylated individuals, dots: controls). The significant factors of each model are shown in the boxes. $P=0$ is $P<0.001$.

39 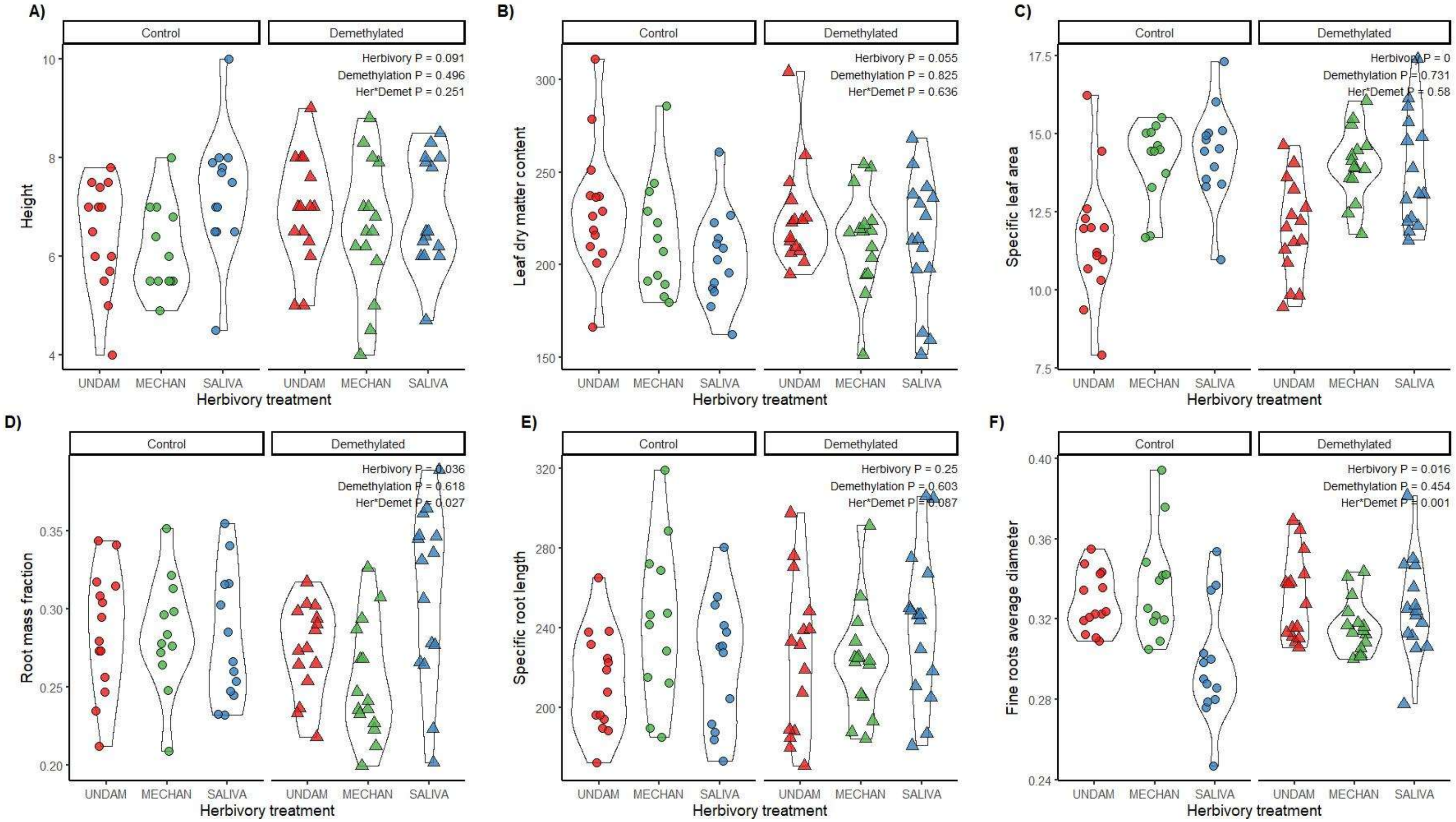


**Figure S3**: Effect of the herbivory and demethylation treatments on different vegetative traits: a) vegetative height, b) LDMC, c) SLA, d) RMF, e) SRL, f) average diameter of fine roots. Kernel density plots are presented as lines outlining the boxplot, with coloured points showing individual plant traits, color-coded by herbivory treatment (red: undamaged, green: mechanical herbivory, blue: herbivory with ibex saliva) and shapes distinguishing demethylation treatment (triangles: demethylated individuals, dots: controls). The significant factors of each model are shown in the boxes. $P=0$ is $P<0.001$.

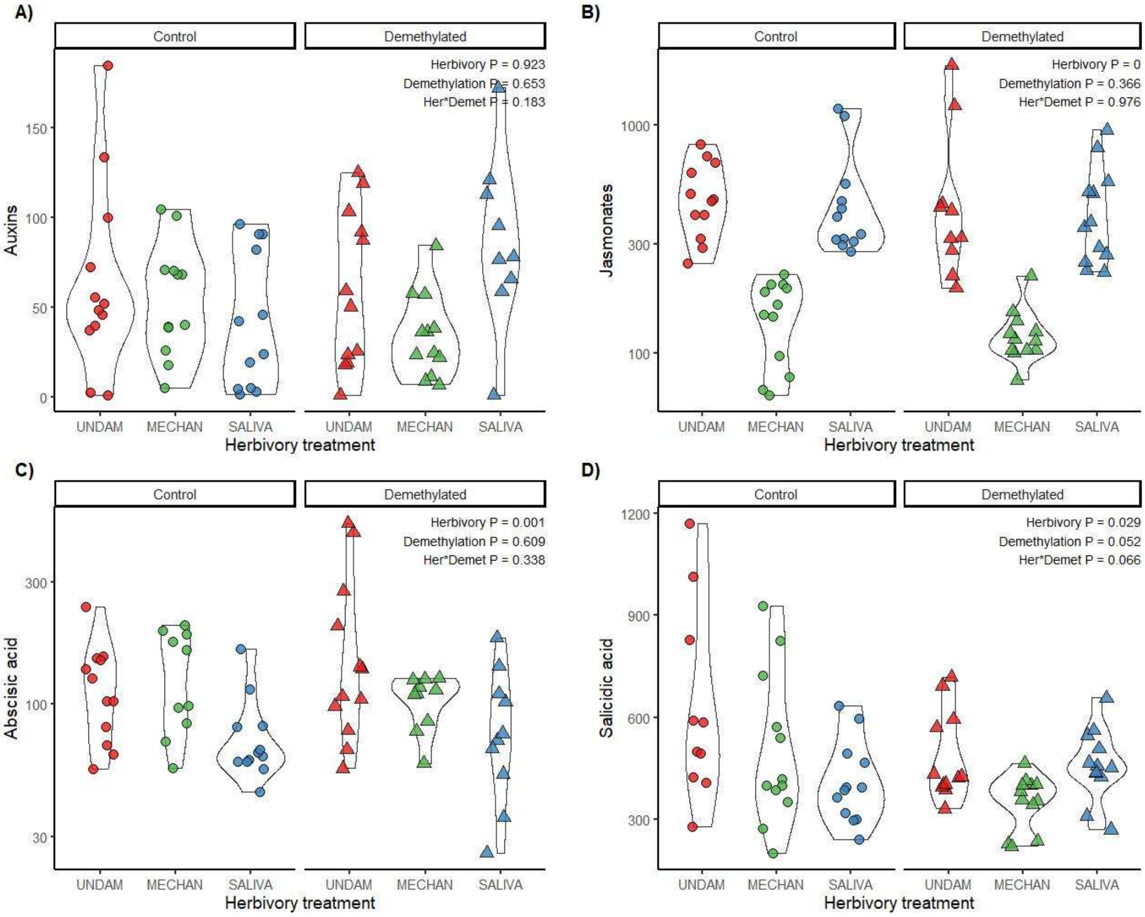


**Figure S4:** Effect of the herbivory and demethylation treatments on phytohormones: a) Auxins, b) Jasmonates, c) Abscisic acid, d) Salicidic acid. Kernel density plots are presented as lines outlining the boxplot, with coloured points showing individual plant traits, color-coded by herbivory treatment (red: undamaged, green: mechanical herbivory, blue: herbivory with ibex saliva) and shapes distinguishing demethylation treatment (triangles: demethylated individuals, dots: controls). The significant factors of each model are shown in the boxes. $P=0$ is $P<0.001$.

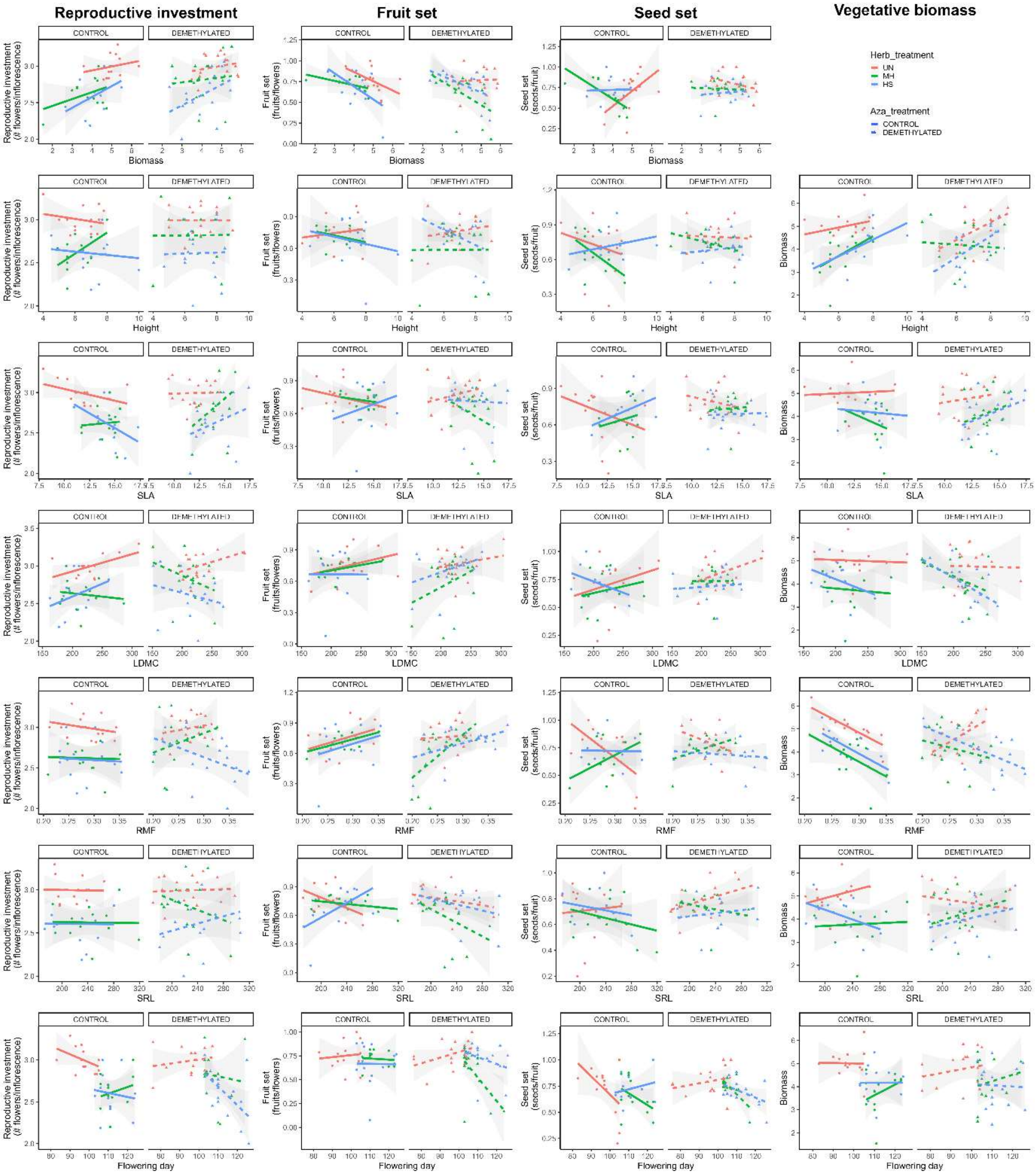


**Figure S5**: Trait–fitness relationships under herbivory and demethylation in *Erodium cicutarium* for functional traits (in rows): biomass, height, SLA, LDMC, RMF, SRL and flowering day on four fitness components (columns from left to right): reproductive investment, fruit set, seed set and vegetative biomass; under the different herbivory and demethylation treatments from selection gradient models. Points are individual plants coloured by herbivory treatment (UN: undamaged; MH: mechanical herbivory; HS: mechanical herbivory plus wild goat saliva) in control (left) and demethylated plants (right); lines are linear regressions with 95% confidence intervals fitted separately for each treatment. Traits and fitness are shown in their original units, so that horizontal shifts among treatments reflect the plastic response to herbivory and slopes indicate the direction of selection in each treatment. Plasticity is adaptive when the shift in trait value follows the direction favoured by the slope in the damaged treatment. Biomass is shown as a predictor only for the reproductive components. Statistical tests of differences in selection among treatments are given in Table S1 and selection differentials in Table S2.

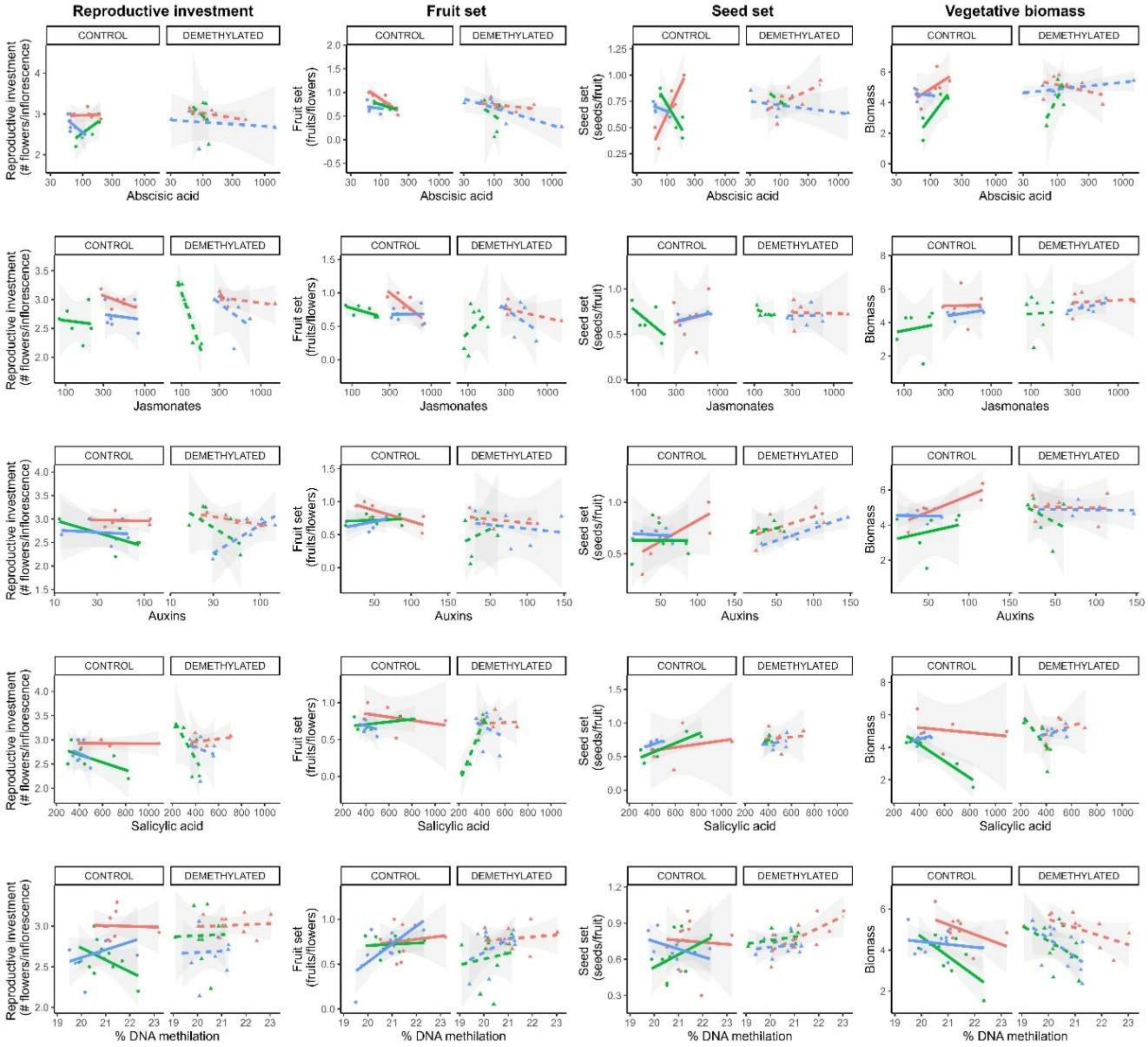



**Figure S6:** Trait–fitness relationships under herbivory and demethylation treatments in *Erodium cicutarium* for phytohormones: abscisic acid, jasmonates, auxins, salicylic acid, and global DNA methylation (in rows) on four fitness components (columns from left to right): reproductive investment, fruit and seed set and biomass; under the different herbivory and demethylation treatments from selection gradient models. Points represent individual plants.

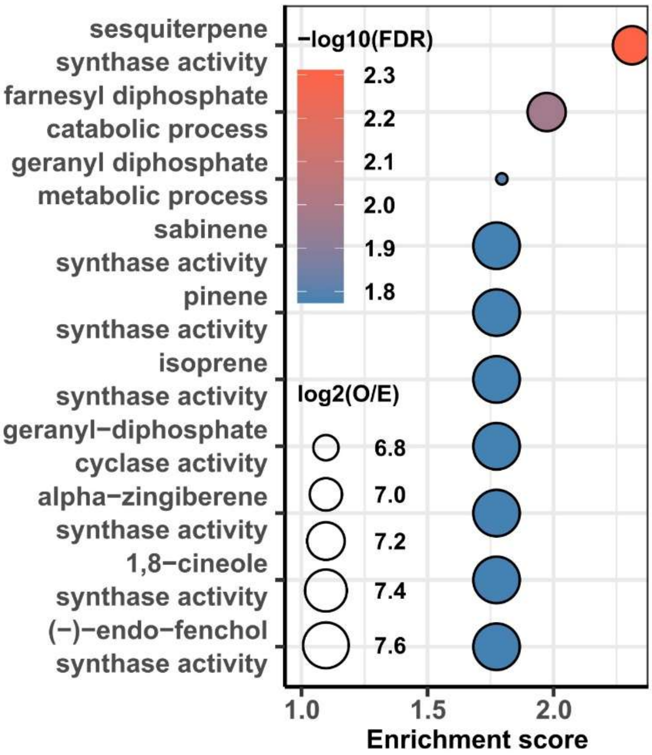


**Figure S7:** Enriched GO terms in the comparison between control and demethylated plants. All shown GO terms belong to the down-regulated by demethylation treatment gene set, no GO terms were statistically significant enriched in the up-regulated by demethylation treatment gene set. Y-axis shows the enriched GO term names and x-axis shows the enrichment score of the GO term (the weighted Fisher’s test score). Circle size represents the fold enrichment of each term between the observed and expected counts in the DEG set (log2(O/E), and colour represents the negative base 10 logarithm of the adjusted P-value from the enrichment analysis (weighted false discovery rate: -log10 (FDR)).

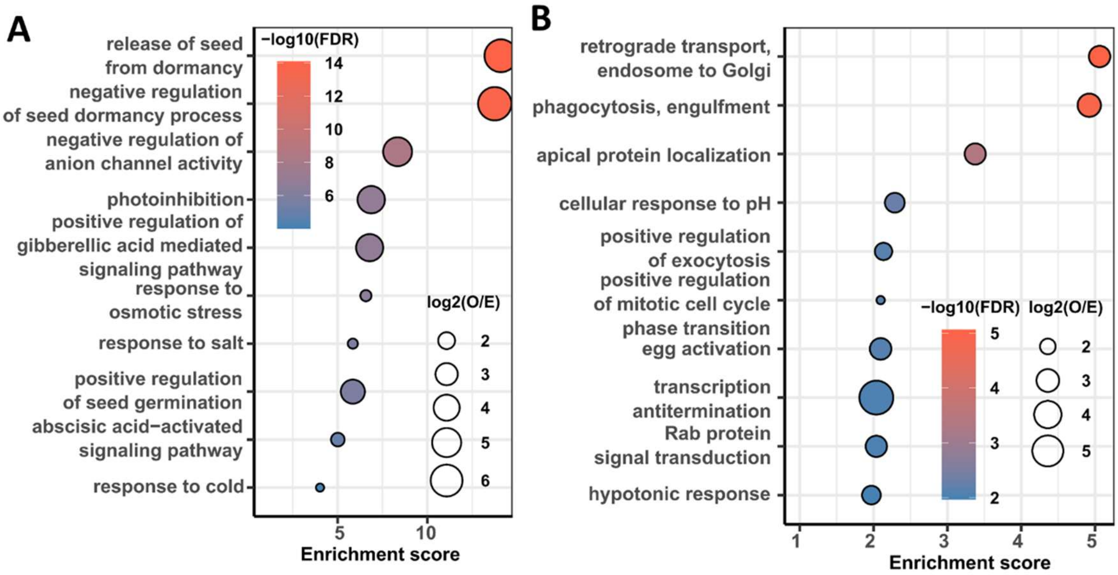



**Figure S8:** Enriched GO terms in the comparison between A) undamaged and mechanical herbivory (UN vs MH) and between B) mechanical herbivory and herbivory with saliva (MH vs HS) in demethylated plants. All shown GO terms in A) belong to the up-regulated by MH treatment gene set, while in B) all belong to the down-regulated by HS because no terms were statistically significant enriched in the other counterpart. Y-axis shows the enriched GO term names and x-axis shows the enrichment score of the GO term (the weighted Fisher’s test score). Circle size represents the fold enrichment of each term between the observed and expected counts in the DEG set (log2(O/E), and colour represents the negative base 10 logarithm of the adjusted P-value from the enrichment analysis (weighted false discovery rate: -log10(FDR)).
